# A deep generative model resolves mosasaur origins and reveals convergence with snakes

**DOI:** 10.64898/2026.12.21.775751

**Authors:** Saneatsu Hashimoto, Masato Tsutsumi, Tatsuya Hirasawa

## Abstract

Whereas molecular sequences are directly inherited across generations, morphological traits are generated anew through ontogeny. Across the tree of life, phylogenies inferred from morphology frequently conflict with molecular trees, partly because morphological character matrices contain heterogeneous structures driven by homoplasy and developmental modularity. Here we develop PHYLTER (phylogeny-guided latent trait encoding and residualisation), a deep generative model that partitions morphological characters into those that recapitulate molecular phylogenies and those that do not. Applying this framework to extant squamates demonstrates that existing morphological matrices indeed contain character combinations capable of recovering molecular topologies. Extending the model to fossil squamates reveals that mosasaurs are closely related to varanoids (monitor lizards) rather than snakes. Moreover, character combinations previously interpreted as synapomorphies uniting mosasaurs and snakes are shown to fall into the non-phylogenetic partition, demonstrating that their resemblance reflects evolutionary convergence. By separating true phylogenetic signal from functional and developmental noise, our approach resolves a longstanding palaeontological debate and provides a generalisable framework for integrating fossil and molecular data.

---

Accurate phylogenetic relationships form the indispensable foundation for reconstructing evolutionary history, revealing the sequence of character acquisitions, the timing of lineage divergences, and the macroevolutionary dynamics that have shaped biodiversity. Yet phylogenies restricted to extant taxa offer an incomplete, and often misleading, view of the past, as extinction has erased transitional morphologies and entire clades that once dominated ancient ecosystems. Incorporating fossil taxa into phylogenetic frameworks is therefore essential for understanding deep-time evolutionary processes^1–3^. As the sole direct record of past life, fossils anchor ancestral state reconstructions, calibrate molecular clocks, and expose true pathways of morphological transformation that cannot be inferred from living descendants alone. Because ancient DNA and proteins rarely survive over geological timescales, however, placing extinct organisms on the tree of life depends almost exclusively on morphological data^4–6^.

Relying on morphological matrices for phylogenetic inference, however, rests on the problematic assumption that coded characters evolve independently and faithfully reflect shared ancestry. In reality, morphological datasets are plagued by two major sources of systematic bias. First, convergent evolution driven by similar ecological pressures frequently generates homoplasy, producing deceptive similarities among distantly related lineages. Second, many anatomical traits are developmentally coupled rather than evolving as independent units. When a single integrated developmental module, the true unit of evolutionary inheritance, is subdivided into multiple discrete characters in conventional matrices, a single evolutionary transition is effectively counted multiple times, inadvertently over-weighting certain traits and distorting phylogenetic reconstruction. Together, these biases explain why morphological phylogenies often conflict with molecular trees and leave the evolutionary placement of key fossil groups unresolved.

While quantitative morphometrics based on three-dimensional images has become increasingly accessible, direct comparisons of mature morphologies in static Euclidean space are not always biologically valid. Morphogenesis is driven by dynamic cell proliferation, deformation, and migration; as recent frameworks incorporating tissue deformation dynamics demonstrate, evaluating development in rescaled spacetime coordinates can fundamentally alter conclusions from interspecific comparisons^7^. Consequently, given our current understanding of evolutionary developmental biology, high-throughput, dynamics-aware three-dimensional morphometrics across broad clades remains impractical. In contrast, traditional discrete character matrices, which rely on natural-language descriptions of anatomical states, encode anatomical units that humans have recognised over centuries of studying biodiversity, intraspecific variation, and selective breeding, and are therefore expected to capture true evolutionary units, at least in part. Furthermore, such discrete characters remain robust even when applied to fossil specimens that have undergone severe taphonomic distortion.

Although genomic shifts range from point mutations to broad synteny alterations, molecular sequences are transmitted via direct replication and evolve in a lower-dimensional space, presenting fewer obstacles to phylogenetic reconstruction than complex morphology. In mammals, for example, molecular analyses have revealed clades whose unifying morphological synapomorphies, such as vertebral formulae, were identified only in hindsight^8^. Using molecular phylogenies as a reference to partition existing morphological character matrices into phylogenetically informative and non-informative combinations should therefore deepen our understanding of the evolutionary dynamics of morphological traits and clarify the phylogenetic placement of fossil groups known only from morphology.

## The deep generative model

Here, we introduce PHYLTER, a deep generative model based on a variational autoencoder (VAE)^9^ that uses a molecular phylogeny as supervision to partition its latent space into two components: a phylogenetically aligned component trained to capture variation congruent with the molecular tree, and a residual component representing the remaining non-phylogenetic variation (Fig. 1). This architecture enables the quantitative extraction of molecular phylogeny-congruent morphological variation alongside the specific anatomical features that drive it, while isolating residual variation for separate inspection. Crucially, representations learned from extant taxa under molecular supervision can be projected onto fossil taxa to evaluate their phylogenetic affinities and the characters supporting them.

**Fig. 1.**
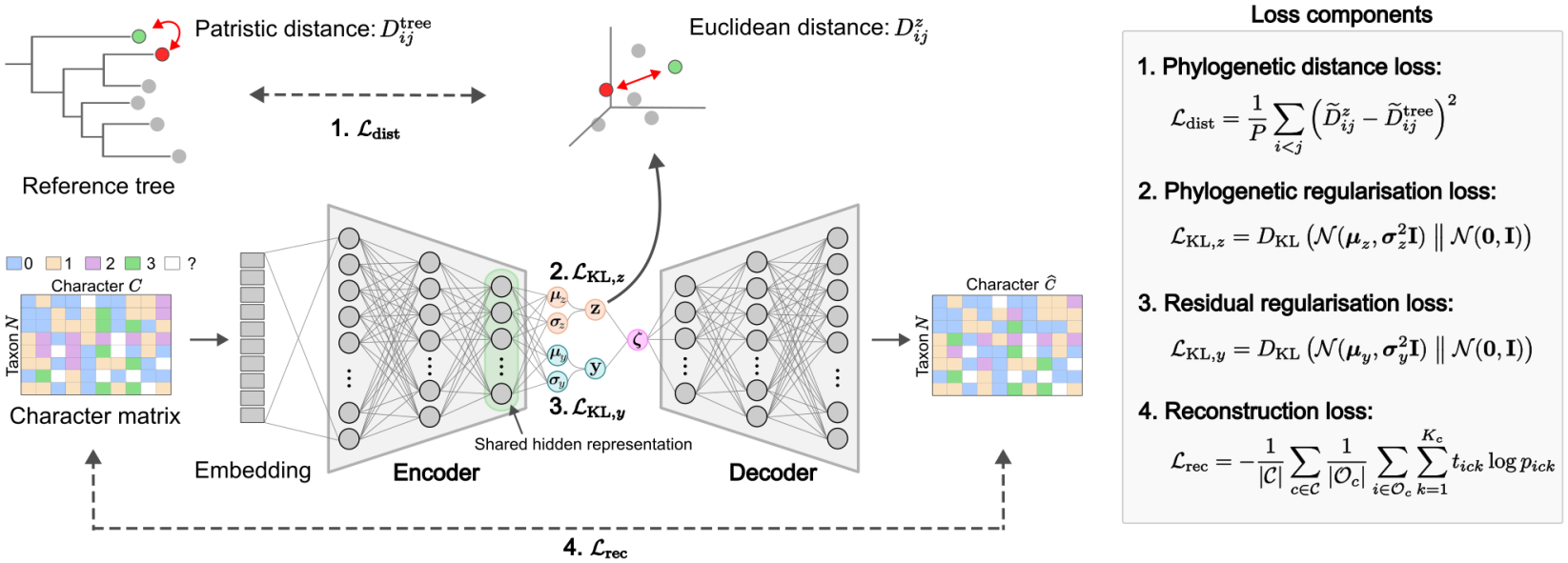
Overview of the PHYLTER framework. PHYLTER takes a morphological character matrix and a reference molecular phylogeny as inputs. An encoder maps the character data of each OTU through a shared hidden representation to two latent components: a phylogenetic component (*z*, orange) and a residual component (*y*, blue). The phylogenetic distance loss (ℒ_dist_) encourages agreement between normalized Euclidean distances in *z* and normalized patristic distances on the reference tree. Kullback–Leibler losses (ℒ_KL,*z*_ and ℒ_KL,*y*_) regularize both latent components towards standard normal priors. The two components are concatenated (*ζ*) and passed to a decoder. The reconstruction loss (ℒ_rec_) measures cross-entropy between observed character-state distributions (*t_c_*) and the predicted distributions (*p_ic_*), excluding missing entries. Colours in the matrices denote character states; white cells in the input matrix denote missing entries. Red and green points identify the same pair of OTUs in the reference tree and phylogenetic latent space, illustrating the distances compared by ℒ_dist_. Loss definitions and implementation details are provided in Methods.

We apply this framework to Squamata, a clade comprising more than 12,000 extant species^10^, with a rich fossil record and an extensive history of morphological and molecular research^11–16^. Discordance between morphology-based and molecular-based hypotheses of squamate evolution has been debated for decades^13, 17–19^. Although molecular analyses have resolved relationships among major extant lineages, including Toxicofera, morphology-only analyses have yielded conflicting topologies—particularly regarding the placement of extinct clades such as Mosasauria and Polyglyphanodontia^13, 17, 18^. Repeated evolutionary convergence in body forms, notably body elongation and limb reduction, has been implicated in this discordance^20^, with major consequences for the inferred affinities of fossil taxa lacking molecular data^17, 21^. Squamates therefore provide an ideal testbed for our approach.

We apply PHYLTER to two comprehensive datasets of discrete squamate morphological characters to quantify how variation separating major lineages versus morphological similarities shared across distantly related clades corresponds to molecular phylogenetic relationships. We then leverage this decomposition to reassess the disputed affinities of fossil squamates and the morphological evidence supporting those placements.

For the main analyses, we used the morphological character matrix of ref. 17 (hereafter REA), which was built on ref. 12 incorporating additional morphological characters. The REA dataset includes 192 operational taxonomic units (OTUs, 141 extant and 51 fossil OTUs) and 691 discrete morphological characters, with broad taxon sampling of the major extant squamate lineages and well-preserved fossil taxa. We also conducted sensitivity analyses using the morphological character matrix of ref. 22 (hereafter SEA) to assess the robustness of the main results to differences in character and taxon sampling. The SEA dataset includes 166 species (95 extant and 71 fossil OTUs) and 394 discrete morphological characters, with broader taxon sampling of early-diverging lepidosaurs.

As supervision for both matrices, we used the large-scale molecular phylogeny of ref. 14, reconstructed using maximum likelihood from 52 genes and 4,162 extant squamate species. We matched the taxon sampling of each morphological matrix to that of the molecular phylogeny^14^ by pruning branches from the molecular tree.

## Model performance and validation

To characterize the model performance of PHYLTER, we first assessed its generalisation to previously unseen OTUs. With the 141 extant OTUs in REA, excluding fossil OTUs from model training, we used family-blocked cross-validation to evaluate performance on OTUs from families excluded from training (Methods). We compared PHYLTER with a simple VAE, in which the latent space was unpartitioned (eight dimensions) and which was trained without the phylogenetic distance loss, using the same data splits for both models. In the phylogenetic component of PHYLTER, Spearman’s rank correlation coefficients (SRCs) between latent and patristic distances exceeded those of the VAE in all five test folds, with a mean SRC of 0.828 compared with 0.658 for the VAE. By contrast, the residual component showed lower SRCs across all five folds, with a mean of 0.396 (Fig. 2a). Tree k-NN preservation (TKP; k = 10) was also higher in the phylogenetic component than in the VAE across all five test folds, averaging 0.790 compared with 0.730 (Fig. 2b). Mean test reconstruction accuracy was 0.877 for PHYLTER and 0.870 for the VAE (Fig. 2c). These results indicate that PHYLTER improved phylogenetic congruence without compromising reconstruction performance. We also compared PHYLTER with models trained using randomized trees (n = 20). These models achieved comparable reconstruction performance (mean test accuracy, 0.877), but lower SRCs and TKP when evaluated against their respective training phylogenies (means, 0.386 and 0.134, respectively; Fig. 2a, b).

**Fig. 2.**
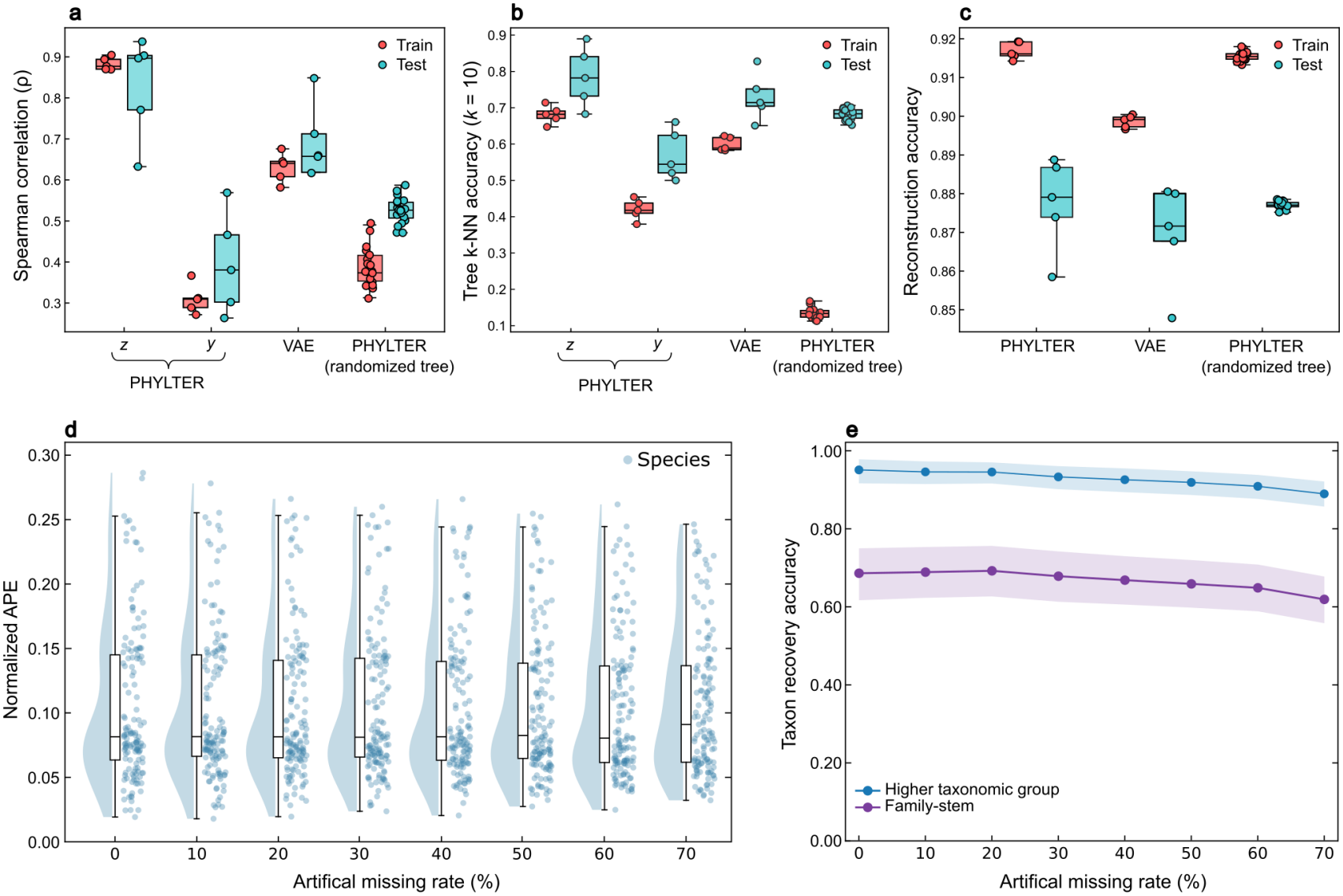
Model performance and prediction of phylogenetic positions for simulated fossils using PHYLTER. **a–c,** PHYLTER’s phylogenetic (*z*) and residual (*y*) components, VAE’s full latent representation, and the phylogenetic component of PHYLTER trained with randomized trees, with Spearman’s rank correlation coefficients (SRCs) between latent Euclidean and reference-tree patristic distances (**a**), tree k-NN preservation (TKP; k = 10) (**b**), and character-state reconstruction accuracy (**c**). Red, training data; turquoise, held-out test data. Each point represents the mean across four training seeds for an individual outer fold (five folds) or the mean across five outer folds for an individual randomized tree (20 trees). **d,** Normalized attachment-point error (APE) for held-out OTUs treated as simulated fossil OTUs under 0–70% artificial missingness. APE is the patristic distance between predicted and reference attachment points divided by backbone-tree diameter. Points show OTU means over seeds and masking replicates; half-violins show their distributions. In **a–d**, boxes show medians and interquartile ranges; whiskers extend to the furthest observations within 1.5 interquartile ranges. **e,** Recovery accuracy for higher taxonomic groups. Lines show means across OTUs; shading shows 95% confidence intervals obtained by bootstrapping OTUs. Recovery criteria are defined in Methods.

We next evaluated PHYLTER’s robustness to place fossil OTUs with extensive missing morphological data. Here, we treated extant OTUs in the outer cross-validation test sets as simulated fossils. These OTUs had been excluded by family from both model training and the molecular phylogenetic backbone. We introduced random missing entries into their morphological character data, producing final missing-data proportions of up to 70%, and tested whether they were correctly placed in their original phylogenetic positions. Median normalized attachment-point error (APE) remained approximately 0.08 at final missing-data levels of 0–60% and increased only slightly to approximately 0.09 at 70% (Fig. 2d). The mean placement error for each simulated fossil OTU was lower than the corresponding expectation under random placement. Taxon recovery accuracy (TRA) for assignment to the eight predefined higher taxonomic groups (Neosphenodontia, Gekkota, Dibamia, Scincoidea, Lacertoidea, Anguimorpha, Iguania, and Serpente) was approximately 0.95 with no added missing data and approximately 0.89 at a final missing-data level of 70%. By contrast, TRA for placement within the attachment region corresponding to the excluded family was approximately 0.69 and 0.62, respectively (Fig. 2e).

## Latent representations of the morphological matrices

We applied PHYLTER and the VAE to the complete REA and SEA datasets, including fossil OTUs, using the model settings selected during validation (Supplementary Data 1). This comparison allowed us to contrast latent representations learned from morphology alone with those additionally constrained by the molecular phylogeny. Across ten training seeds, mean reconstruction accuracies were 0.910 and 0.912 for PHYLTER in REA and SEA, respectively, compared with 0.894 and 0.902 for the VAE (Extended Data Fig. 1a). Examples from 20 extant OTUs from REA spanning major clades illustrate the recovery of observed character-state combinations from the learned latent representations (Extended Data Fig. 2a). Mean SRCs between latent distances and reference phylogenetic distances among extant taxa were 0.883 and 0.900 for PHYLTER’s phylogenetic component in REA and SEA, respectively, compared with 0.612 and 0.652 for the VAE (Extended Data Fig. 1a–c). During training, correlations with reference phylogenetic distances initially increased in the residual component but subsequently declined, whereas those in the phylogenetic component remained high (Extended Data Fig. 2b, c). These trajectories suggest that training progressively separates the latent representations, retaining correspondence with the reference phylogeny in the phylogenetic component while reducing it in the residual component. SRCs calculated for individual OTUs were also higher for PHYLTER’s phylogenetic component than for the VAE for every extant OTU in both datasets. TKP improved for many OTUs, although the magnitude of improvement varied among clades: in REA, for example, improvements were pronounced in Lacertoidea but modest in Gekkota and Iguania (Extended Data Fig. 2d, e).

We next visualized the latent representations using UMAP for REA (Fig. 3a, b) and SEA (Extended Data Fig. 3a, b). In the VAE representations, distantly related taxa with reduced or absent limbs occurred close together, including Serpentes, Dibamia, Amphisbaenia, and Anguinae in REA, and Amphisbaenia, *Dibamus*, *Lialis*, *Pygopus*, and *Anniella* in SEA, whereas Serpentes remained separate. In both datasets, the occupied showed less overlap regions of the UMAP projection in PHYLTER’s phylogenetic component than in the VAE. This contrast was particularly evident for Lacertoidea and Anguimorpha in REA, whose distributions overlapped extensively in the VAE (Fig. 3a, b).

**Fig. 3.**
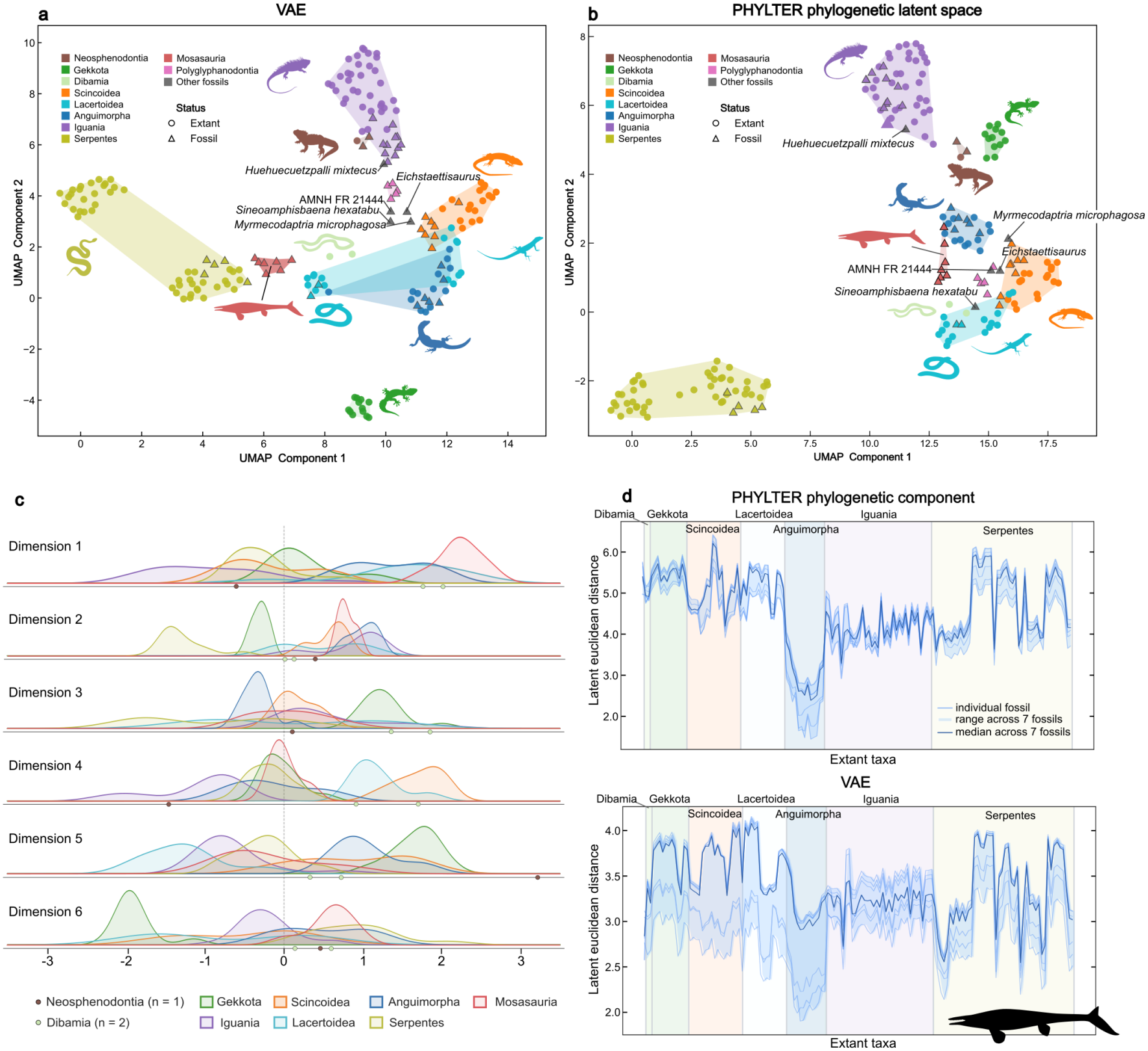
Latent representations of extant and fossil lepidosaurs. **a,b,** Uniform manifold approximation and projection (UMAP) of VAE latent representations (**a**) and PHYLTER phylogenetic representations (**b**) for the REA dataset. Circles indicate extant OTUs and triangles indicate fossil OTUs. Extant OTUs are coloured by higher taxonomic groups. Fossil OTUs are shared the colour of their higher taxonomic group in the reference phylogeny if their nearest extant OTUs belongs to that group in at least six of ten PHYLTER seeds. Otherwise, they are colour grey. Mosasauria and Polyglyphanodontia have separate colours. Neighbours are identified by Euclidean distance in the original six-dimensional PHYLTER phylogenetic latent space. Colours are consistent across **a** and **b**, and shaded polygons show the convex hulls of OTUs sharing the same colour. **c,** Distributions along the six PHYLTER phylogenetic latent dimensions. Curves show kernel density estimates; points show individual OTUs coordinates for Neosphenodontia (*n* = 1) and Dibamia (*n* = 2). Dashed lines mark zero. Panels **b** and **c** show the same PHYLTER model; a shows the VAE with the corresponding seed. **d,** Euclidean distances from seven mosasaurian fossils to extant taxa in PHYLTER phylogenetic space (top) and VAE latent space (bottom). Thin lines show distances for individual fossil OTUs, calculated as the median across ten seeds for each fossil–extant OTU pair. Dark lines and shaded bands show the median and minimum–maximum range, respectively, across the seven fossil OTUs. Background colours denote extant higher taxonomic groups. Silhouettes are from PhyloPic (https://phylopic.org/).

To identify the combinations of morphological characters represented along each latent dimension, we performed latent traversals^23^. We varied one latent coordinate at a time from −3σ to +3σ while holding all other coordinates fixed and examined the resulting changes in character-state probabilities predicted by PHYLTER (Methods; Supplementary Data 2, 3). Changes in the predicted state distribution for each character were quantified using Hellinger distance, a measure of dissimilarity between probability distributions^24^ (Methods). Values range from 0 for identical distributions to 1 for distributions with no overlap. By relating these changes to the distribution of OTUs along each dimension, we could interpret differences among OTUs in the latent space in terms of morphological character states. We refer to sets of characters whose predicted state probabilities change as the same latent coordinate is varied as morphological combinations. The six phylogenetic dimensions were associated with different morphological combinations, and higher taxomic group differed in their coordinate distributions along these dimensions in REA (Fig. 3c) and SEA (Extended Data Fig. 3c). In REA, we examined the latent representation of six characters supporting Toxicofera in ref. 17 by quantifying changes in observed-state probabilities along individual latent dimensions. Across Iguania, Anguimorpha and Serpentes, the largest responses occurred along Phylogenetic Dimensions 2, 4, 5 and 6 (one, three, one and one characters, respectively; Extended Data Fig. 4a). On the other hand, *Sphenodon* occupied a coordinate within the range of Iguania along Phylogenetic Dimension 4, with the clearest separation along Dimension 5 (Fig. 3c). All nine characters identified by ref. 13 as synapomorphies of Pan-Scleroglossa showed their largest mean absolute responses along Dimension 4 (mean |ΔP| = 0.36), with additional responses along Residual Dimension 2 (0.22). Traversal along Phylogenetic Dimension 4 increased observed-state probabilities in both *Sphenodon* and Iguania (mean ΔP = 0.34 for each; Extended Data Fig. 4). These latent representations likely reflect complicated morphological combinations uniting Toxicofera, while Pan-Scleroglossa is supported by low dimensional, or simple, representations.

## Phylogenetic placements of fossil squamates

PHYLTER represents fossil OTUs using morphology alone within a latent space trained to reflect molecular phylogenetic distances among extant OTUs. We therefore compared latent distances between fossil and extant OTUs to infer fossil affinities. In both matrices, fossil iguanians, including *Priscagama* and *Phrynosomimus*, and fossil snakes, including *Najash* and *Dinilysia*, were located close to extant members of their respective higher taxonomic groups, consistent with previous phylogenetic studies^12, 13, 22, 25^ (Extended Data Figs. 5). In SEA, stem lepidosaurs and non-lepidosaurian diapsids occurred around *Sphenodon* in the UMAP visualization, occupying a region distinct from those of the major extant squamate groups (Extended Data Fig. 3a, b). However, positional stability varied among fossil OTUs, with the nearest extant higher taxonomic group in the phylogenetic latent space varied substantially across random seeds. Detailed comparisons of fossil–extant distance relationships and their stability across seeds are provided in Supplementary Data 1.

Some fossil OTUs showed no clear affinity to any particular extant group in the VAE but were distinctly closer to a specific extant group in PHYLTER’s phylogenetic component. Notably, PHYLTER recovered an anguimorph affinity for Mosasauria both in REA and SEA (Fig. 3b, Extended Data Fig. 3b). This result bears on a longstanding debate in three major hypotheses: Mosasauria has been placed within Anguimorpha, particularly close to Varanoidea^12, 26–28^, as the sister group of Serpentes under the Pythonomorpha hypothesis^29–33^, or near the squamate root^13^. Several recent analyses combining morphological and molecular data have supported Pythonomorpha^17–19, 22, 25^.

In REA, Euclidean distances in the unconstrained VAE representation showed limited separation between affinities to Anguimorpha, Serpentes and several other major squamate groups. By contrast, in the phylogenetic component of PHYLTER, proximity to Anguimorpha became more distinct, whereas distances to Serpentes remained comparable to those to Iguania (Fig. 3d). The nearest extant taxon belonged to Varanoidea for every sampled mosasaurian OTUs, identifying Varanoidea as the principal focus of this affinity (Supplementary Data 1). SEA differed substantially from REA in its sampling of Mosasauria, including early-diverging mosasaurids and non-mosasaurid relatives. Four of the six focal OTUs in SEA were most frequently associated with Anguimorpha across training seeds, a tendency also recovered by the standard VAE. The other two fossil OTUs, *Adriosaurus* and *Dolichosaurus*, had high proportions of missing data and varied in their nearest extant groups across random seeds in both models (Supplementary Data 1).

To identify the morphological combinations underlying the proximity to Varanoidea, we examined latent traversals along the phylogenetic dimensions contributing most to this proximity. In REA, decomposition of the difference in squared Euclidean distances between group centroids showed that Dimensions 1 and 2 together accounted for 92.4% of the positive contributions to this proximity (51.4% and 41.0%, respectively), with Dimension 2 showing higher sensitivity (Fig. 4; Supplementary Figure 1 and Supplementary Data 2). When the 691 characters in REA were classified by their developmental origin (Methods, Extended Data Fig. 6) and ranked by traversal sensitivity along Dimension 2, neurocranial characters derived from cranial neural crest cells and head mesoderm were strongly enriched among the highest-ranking characters (Fig. 4a and Supplementary Data 2).

**Fig. 4.**
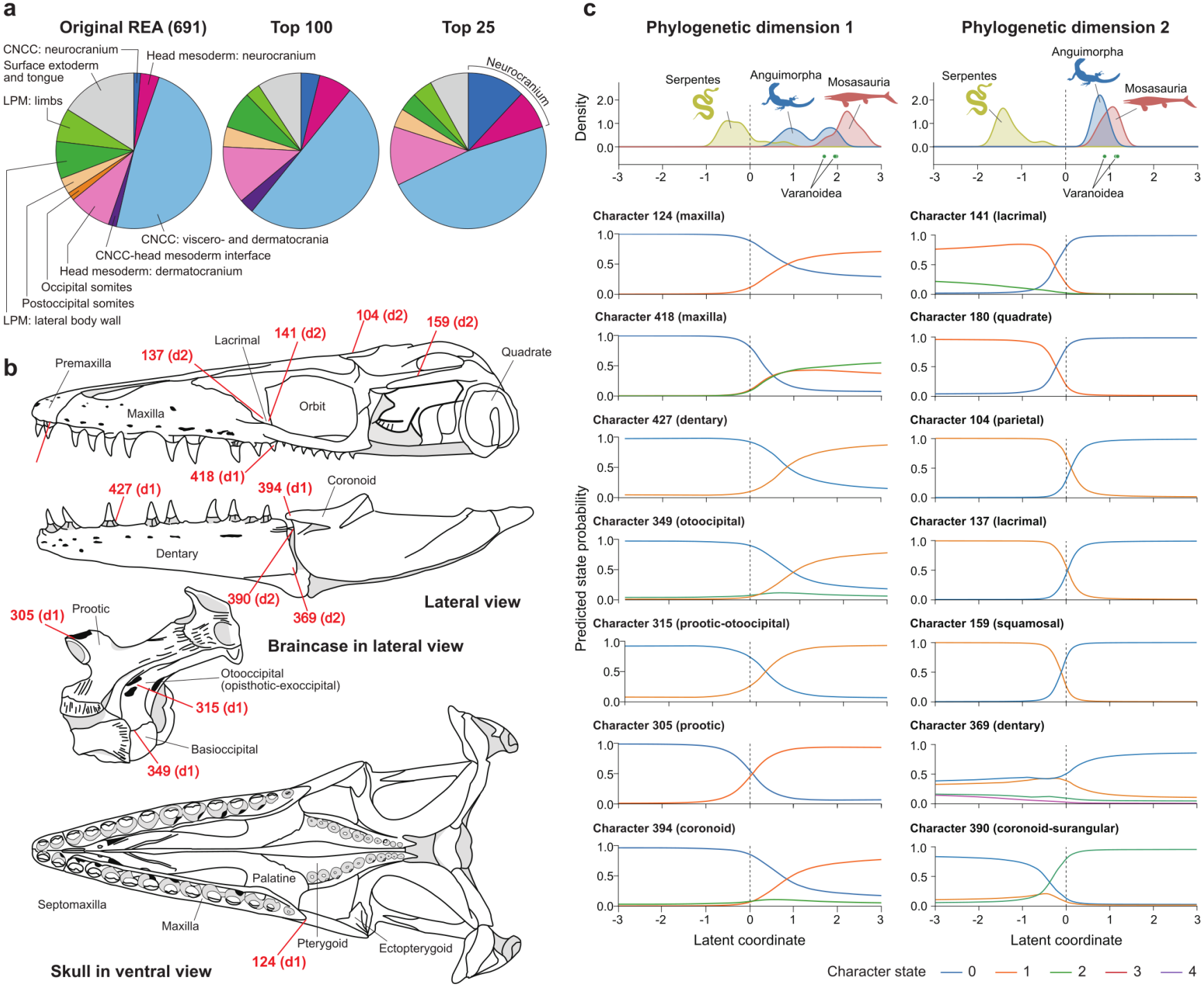
Morphological characters behind the varanoid affinity of the Mosasauria. **a,** Proportions of developmental categories for the original REA character matrix and the characters among the top 100 and top 25 in terms of traversal sensibility in Phylogenetic Dimension 2. **b,** synapomorphies mapped on the skull and lower jaw of *Platecarpus ictericus* (American Museum of Natural History, New York, USA (AMNH) FARB 1821) and the braincase of *Platecarpus* sp. (AMNH FARB 1488), recovered in the Phylogenetic Dimension 1 and 2. Redrawn from ref. 34. **c**, latent traversal analyses showing character state responses in the Phylogenetic Dimensions 1 and 2. CNCC, cranial neural crest cells; d1, Phylogenetic Dimension 1; d2, Phylogenetic Dimension 2; LPM, lateral plate mesoderm.

This latent traversal analysis also revealed that synapomorphies previously proposed to unite Mosasauria and Varanoidea indeed act as phylogenetic signals in PHYLTER (Fig. 4b, c), including the alar process of the prootic (character 305)^35^, short maxillary process and maxillary tooth row (characters 124 and 418)^27^, and contacts between the coronoid and surrounding mandibular bones (character 390)^28^.

In SEA, Dimension 2 alone accounted for 80.4% of the positive contributions to the proximity of Mosasauria to Anguimorpha relative to Serpentes. Latent traversals along this dimension also revealed similar predicted character-state distributions in Mosasauria and Varanoidea for characters of the mandible and temporal suspensorium (Supplementary Table 1).

## Detected convergence in squamates

We next examined whether the residual component captured biologically interpretable features that were not aligned with the reference phylogeny. In both matrices, distantly related limbless and limb-reduced taxa occupied overlapping coordinate ranges in the residual component. In REA, Serpentes, Amphisbaenia and Dibamia were concentrated at negative values along Residual Dimension 1 (Fig. 5a). Delma and Lialis within Gekkota, and Anniella within Anguimorpha, also occupied negative values, unlike the other extant members of their respective major groups.

**Fig. 5.**
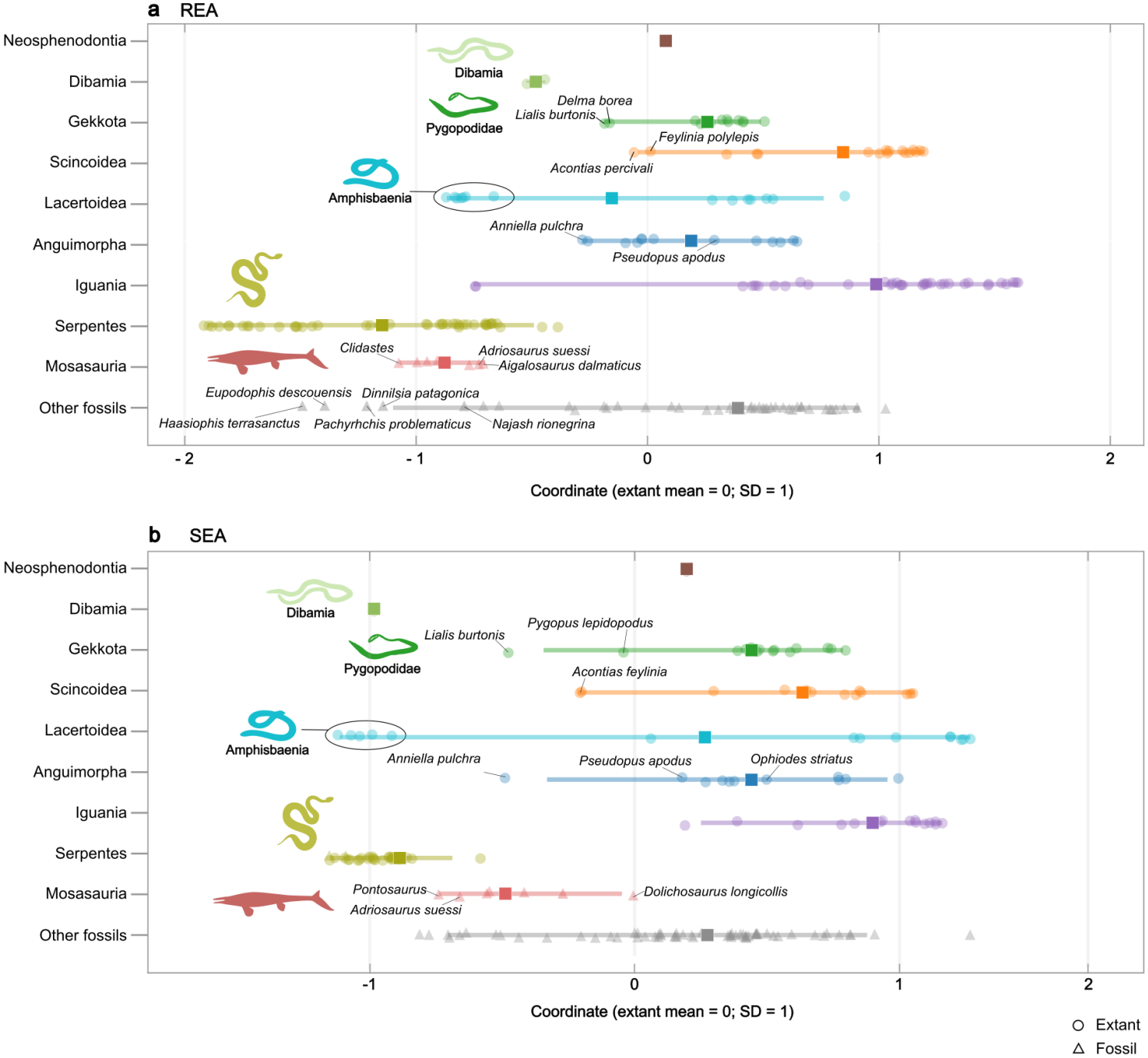
Convergent limb reduction, limb loss and axial elongation in PHYLTER residual latent space. **a,b,** Distributions of extant and fossil OTUs along selected PHYLTER residual latent coordinates, highlighting lineages with independently evolved limb reduction or loss and axial elongation, in REA(**a**) and SEA(**b**). The first residual coordinate is shown in a and the sign-reversed second coordinate in **b**. Coordinates are standardized within each dataset using the mean and standard deviation of extant OTU coordinates. Circles indicate extant OTUs and triangles indicate fossil OTUs. Colours denote higher taxonomic groups. Mosasauria OTUs assigned a separate colour, and other fossil OTUs are shown in grey. Squares indicate group means, and thick and thin horizontal lines span the 25th–75th and 2.5th–97.5th percentiles, respectively. Labels identify selected OTUs exhibiting limb reduction or loss, or axial elongation; ellipses highlight amphisbaenians. Silhouettes illustrate representative body forms and are from PhyloPic (https://www.phylopic.org/).

Despite differences in taxon sampling, SEA likewise showed a concentration of limbless and limb-reduced taxa within a common coordinate range, primarily at positive values along Residual Dimension 2 (Fig. 5b). However, No clear morphological interpretation emerged for Residual Dimension 1 in SEA from the combined examination of OTU distributions and decoder traversal responses (Supplementary Fig. 1 and Supplementary Data 3). These results suggest that the residual component represented similarities shared by limbless and limb-reduced taxa that did not follow their phylogenetic affiliations.

Snake-like body forms characterized by axial elongation and limb reduction are inferred to have evolved independently in multiple squamate lineages^20, 36, 37^. Their evolution has been linked to locomotion through structurally complex environments, including soil, leaf litter and dense vegetation^20, 38, 39^. These lifestyles have been associated with variation in head shape and the compactness and thickness of skull roof bones, as well as in the axial and appendicular skeletons^40, 41^. We therefore examined decoder-predicted character-state probabilities at coordinates occupied by limbless and limb-reduced taxa along Residual Dimension 1 in REA. Characters showing large differences in predicted state distributions between these taxa and the comparison group spanned multiple anatomical regions, including the vertebrae, limb girdles, cranium, mandible, dentition and tongue. Cranial characters included the parietal sagittal crest, the length of the supratemporal process of the parietal, and parietal contacts with the prootic and supraoccipital (Supplementary Figure 1). Highly ranked characters also included the relative positions of the vagus and hypoglossal foramens (character 348) and dermal skull bone ornamentation (character 572). For these two characters, the decoder assigned higher probabilities to states, which have been linked to miniaturization or fossoriality^13^ for limbless and limb-reduced taxa than for the comparison group. Decoder predictions also favoured recurved, widely spaced teeth in these taxa, matching states previously proposed as convergent adaptations for prey grasping^13^ (Supplementary Data 2).

In SEA, characters of the axial skeleton, girdles, and limbs were more prominent among the highest-ranked characters along Residual Dimension 2 than in REA. Moreover, character states corresponding to the absence of the epipterygoid and squamosal (characters 150 and 69, respectively), reduction or absence of the internal trochanter of the femur (character 376), and a posterolingual position of replacement teeth (character 265) had higher predicted probabilities in limbless and limb-reduced taxa than in the comparison group, consistent with the direction of the differences observed in REA (Supplementary Data 3).

Together, these results indicate that morphological combinations associated with convergent limb reduction and loss were represented in the residual component across matrices with different taxon and character sampling. Decoder-generated character-state probability profiles linked these combinations to features of the cranial, axial, and appendicular skeletons previously associated with fossoriality and miniaturization, supporting the interpretation that the residual component represented morphological combinations associated with convergence.

Crucially, Mosasauria showed proximity to Serpentes in the residual component, which also grouped distantly related limbless and limb-reduced OTUs (Fig. 5). This proximity was most evident along Residual Dimension 1 in REA and Residual Dimension 2 in SEA, where the coordinate ranges of Mosasauria and Serpentes overlapped (Fig. 5a, b). Latent traversals revealed similar morphological features associated with this proximity. In both datasets, the predicted probabilities of a posterolingual position of replacement teeth, absence of autotomic septa of the caudal vertebrae, and ventrolaterally-oriented zygosphene articular facets increased in both groups (Extended Data Fig. 8c, d). We also identified 23 characters in REA and 12 in SEA that corresponded directly to characters previously proposed to support Pythonomorpha^28^. Several of the previously proposed supporting states showed increases in predicted probability in both Mosasauria and Serpentes, including features of the lower jaw and accessory vertebral articulations (Extended Data Fig. 8a, b; Supplementary Table 2). The phylogenetic significance of these lower jaw and vertebral similarities has been questioned by ref. 28, who highlighted anatomical differences between mosasaurians and snakes. Together with the proximity of Mosasauria to Varanoidea in the phylogenetic component, these results suggest that some of the morphological similarities supporting Pythonomorpha likely reflect either an evolutionary convergence or a retention of ancestral states.

## Discussion

For the first time in the long history of reconstructing phylogenetic relationships based on morphology, this study presents a framework that quantitatively compares morphology with an independent reference based on molecular sequences transmitted through direct replication. Our results demonstrate that the morphologies humans have long described in natural language indeed retain genuine phylogenetic signal. Moreover, even for fossil taxa lacking molecular data, partitioning phylogenetically informative from non-informative characters enables quantitative comparison of alternative phylogenetic positions. This provides a foundation for using deep learning to further refine the sustained efforts of phylogenetic reconstruction, spanning from early mechanistic attempts such as Haeckel (1866)^26^ to contemporary methods, aimed at elucidating evolutionary relationships. Coincidentally, Haeckel positioned mosasaurs as close relatives of monitor lizards^26^, and the case study initially applied in this study demonstrated that this was correct.

Within Squamata, partitioning morphological characters with PHYLTER revealed that morphological characters retaining deep, superfamily-level phylogenetic signal are concentrated particularly in the neurocranium (Fig. 4a). Rather than being randomly distributed across characters, high Hellinger distances are locally clustered along the developmental ordering, forming contiguous blocks corresponding to shared developmental origins (Extended Data Fig. 6). This pattern likely reflects the presence of developmental coupling within the morphological character matrix. That is, conventional morphological matrices appear to have inadvertently weighted certain developmental genetic units by treating them as multiple independent characters.

On the other hand, our study had a limitation in resolving relationships between lower taxonomic groups. Across both matrices, PHYLTER generally improved correspondence with molecular phylogenetic distances, whereas gains in tree-neighbour preservation were more variable among clades, and some higher taxonomic groups showed only limited improvements in SRC or TKP, suggesting that lower taxonomic group-level, namely genus- to family-level, phylogenetic relationships are elusive in PHYLTER under the current settings. Also, in the simulated-fossil analyses, family-stem recovery was less accurate than recovery of higher taxonomic groups.

Limited local resolution may reflect insufficient morphological information, uncertainty in the reference phylogeny or constraints of the learning framework. A biological explanation is also possible: lineages within clades recognized as superfamilies may share directions and ranges of morphological evolution, making broad affinities more readily distinguishable than finer relationships within these clades. Expanded OTUs and character sampling, comparisons across alternative reference phylogenies, and training objectives that place greater emphasis on local relationships could help assess these possibilities. Such evaluations could clarify whether finer relationships are poorly represented because relevant information is missing from the datasets, is not fully captured by the model, or is intrinsically limited in morphology.

These evaluations would also provide a basis for testing PHYLTER beyond Squamata, including groups with different evolutionary histories and few living representatives. Establishing its applicability across these settings could extend molecularly informed assessments to a broader range of fossil higher taxonomic groups. By linking morphological evidence from fossil OTUs with molecular phylogenetic information from extant OTUs, PHYLTER offers a step towards a more integrated assessment of evolutionary relationships in palaeontology.

## Methods

### Morphological and molecular phylogenetic datasets

We used two published morphological character matrices: Reeder et al. (2015; REA)^17^ for the main analyses and Simões et al. (2026; SEA)^22^ for additional analyses examining sensitivity to character and taxon sampling. REA comprises 691 discrete morphological characters scored for 192 operational taxonomic units (OTUs), including 141 extant and 51 fossil OTUs. It extends the 610-character matrix of Gauthier et al. (2012) through the addition of 81 characters, primarily describing squamation and external morphology. SEA comprises 394 morphological characters scored for 166 OTUs and derives from successive revisions and expansions of the dataset introduced by ref. 19. It includes fossil and extant squamates, sphenodontians, stem lepidosaurs and non-lepidosaurian reptiles. For model input, character states were treated as categorical variables, with state labels mapped to consecutive integer indices separately for each character. No ordering among states was imposed. Unknown or inapplicable entries were both treated as unobserved and excluded from the reconstruction loss. For entries containing multiple coded states, the reconstruction target assigned equal probability to each listed state. These coding procedures were applied consistently to extant and fossil OTUs. We used the molecular phylogeny of ref. 14, based on 52 genes and 4,162 squamate species, as the reference for phylogenetic supervision. Extant OTUs in each morphological matrix were matched to the reference molecular phylogenetic tree at the species level wherever possible, after taxon-name reconciliation. OTUs without direct species-level matches were assigned proxy positions using sampled congeners or their most recent common ancestor (MRCA). Complete OTU-to-tree correspondences, including the reference-tree tips used to defining each proxy position and the rationale for exceptional assignments, are provided in Supplementary Table 3. The reference tree was then pruned to retain the corresponding tips or proxy positions, and pairwise patristic distances were calculated from its branch lengths (Fig. 1).

### Model architecture

This study aims to reconstruct morphological character matrices while separating their latent representation into phylogenetic and residual components. We propose PHYLTER (PHYlogeny-guided Latent Trait Encoding and Residualization), a deep generative model based on the variational autoencoder (VAE)^9^.

Throughout the following description, *i* indexes OTUs, *c* indexes morphological characters, and *k* indexes the encoded states of a character. We denote the morphological input for OTU *i* by **x***_i_* and the number of encoded states for character *c* by *K_c_*. Each state of each morphological character was assigned a learnable embedding vector. The input representation was defined as

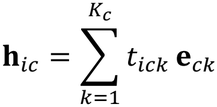

where **e***_ck_* is the learnable embedding vector for state *k* of character *c*, and *t_ick_* is the corresponding input weight. For a single observed state, its weight was set to 1 and all other weights to 0. For entries containing multiple coded states, equal weights summing to 1 were assigned to the listed states. Unknown or inapplicable entries were represented by zero vectors and excluded from the reconstruction loss. For observed entries, the same state weights were used as reconstruction targets. The embedding vectors for all characters were concatenated into a single input vector for each OTU and passed to the encoder. These procedures were applied consistently to extant and fossil taxa.

As in a conventional VAE, PHYLTER consists of an encoder that compresses the input morphological characters into a low-dimensional latent representation and a decoder that reconstructs the original characters from this representation. The encoder estimates a mean and variance defining a normal distribution for each latent dimension. In PHYLTER, the latent representation is divided into a phylogenetic component, **z***_i_*, and a residual component, **y***_i_*, each with its own mean and variance vectors. Values sampled from both components are concatenated to form the complete latent vector, ***ζ****_i_* = [**z***_i_*; **y***_i_*]. This vector is passed to the same decoder, allowing both components to contribute jointly to morphological reconstruction. The decoder uses the sampled values to predict a probability distribution over the states of each morphological character. For each character, a softmax function converts the decoder’s output scores (logits) into state probabilities that sum to one:

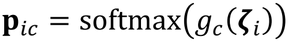

where *g_c_* maps the complete latent vector to the logits for character *c*, and **p***_ic_* is the vector of predicted state probabilities.

The model is trained by jointly minimizing three objective losses: a reconstruction loss, ℒ_rec_, a Kullback–Leibler (KL) regularization loss, ℒ_KL,*u*_, and a phylogenetic distance loss, ℒ_dist_. The reconstruction loss encourages the decoder to recover observed character states using information from both latent components. The KL regularization loss encourages the distributions estimated by the encoder to remain close to standard normal priors, whereas the phylogenetic distance loss encourages distances in the phylogenetic component to match those on the reference tree. The objective is defined for a set of *N* taxa. The partitioning of taxa for model fitting, selection and evaluation is described in the following section.

The reconstruction loss is defined as the categorical cross-entropy between the observed and predicted character-state distributions:

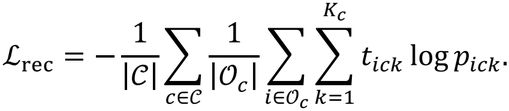

where *C* is the number of included characters, *O_c_* is the set of taxa with observed entries for character *c*, and *n_c_* is its size. The vectors **t***_ic_* and **p***_ic_* represent the target and predicted state probabilities, respectively. Unknown or inapplicable entries were excluded. Only characters with at least two encoded states and at least one observed entry were included. Losses were averaged across observed OTUs within each character and then across characters, giving each included character equal weight.

The KL regularization loss is the mean Kullback–Leibler divergence between the approximate posterior distribution inferred by the encoder and the standard normal prior N(**0**, **I**). The KL regularization loss for each latent component was defined as

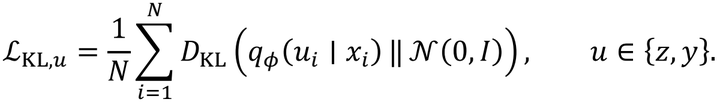

where *q_φ_*(*u_i_* ∣ *x_i_*) is the approximate posterior distribution for the phylogenetic component **z***_i_* or residual component **y***_i_*, parameterized by the encoder. Here, **0** is the zero mean vector and **I** is the identity covariance matrix, with dimensions matching the corresponding component. The approximate posterior was assumed to factorize across the two components, and their KL regularization losses were calculated separately.

We calculated Euclidean distances between the posterior mean vectors of taxa in this component and compared them with the corresponding reference-tree patristic distances. Each set of distances was normalized by its mean pairwise distance. The phylogenetic distance loss was defined as

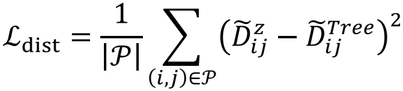

where *P* is the set of unordered pairs of distinct taxa represented in the reference tree, 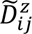 and 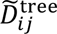 are the normalized latent and patristic distances respectively.

The overall objective is therefore given by ℒ = ℒ_rec_ + *β_z_*ℒ_KL,*z*_ + *β_y_*ℒ_KL,*y*_ + *λ*_dist_ℒ_dist_. Here, *β*_z_ and *β*_y_ control the strength of KL regularization applied to the phylogenetic and residual latent subspaces, respectively^23^, whereas *λ*_dist_ controls the strength of the phylogenetic distance constraint. Both latent components contribute to morphological reconstruction, but only the phylogenetic component is subject to the distance constraint. This allows morphological information that is useful for reconstruction but less compatible with reference-tree distances to be retained through the residual component.

A double cross-validation procedure was used to divide the extant OTUs into training, validation and test sets^42^. Approximately 20% of OTUs were held out as a test set for evaluating generalization performance, while the remaining approximately 80% were used for model training and selection. Within this remaining subset, approximately 75% of OTUs were used for training and 25% for validation, corresponding to approximately 60% and 20% of the full dataset, respectively. Validation performance was used to select hyperparameter configurations without using the test data. This procedure was repeated across five outer folds, with each fold serving once as the test set. Within each outer training set, four-folds inner cross-validation was used for model selection. To account for phylogenetic non-independence among OTUs, both outer and inner partitions were made at the family level^43^. All OTUs belonging to the same family were assigned to the same subset in each split, preventing members of a family from occurring in both the training and validation or test sets. Consequently, the proportions of OTUs in each subset varied among folds. We examined alternative total latent dimensionalities, allocations between the phylogenetic and residual components, and weights for the KL regularization and phylogenetic distance terms. Hyperparameter configurations were selected by considering the trade-off between reconstruction loss and phylogenetic congruence on the inner validation sets. The selected configuration was then retrained on the entire corresponding outer training set and evaluated on the held-out test set. Candidate parameter values and validation performance are provided in Supplementary Table 4.

Model performance was evaluated in terms of morphological reconstruction and congruence with the reference molecular phylogeny. Reconstruction was assessed using the reconstruction loss and character-wise accuracy, calculated over observed entries and averaged across characters. Unknown or inapplicable entries were excluded.

Phylogenetic congruence was assessed using Spearman’s rank correlation coefficient (SRC) and Tree k-NN preservation (TKP). SRC (*ρ*) was calculated between pairwise distances in the latent space and the corresponding patristic distances on the reference tree:

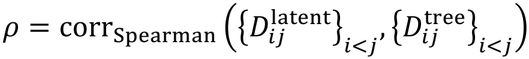

where 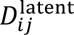 is the Euclidean distance between the posterior mean vectors of OTUs *i* and *j* in the latent component under evaluation, and 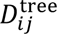 is their patristic distance on the reference tree.

Following the neighbourhood preservation criterion of ^44^, TKP was calculated as

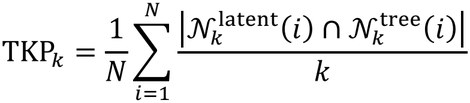

where 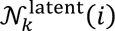 and 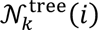 denote the sets of *k* nearest neighbours of OTU *i* in the latent space and on the reference tree, respectively, excluding the focalOTU.

Latent representations were visualized in two dimensions using uniform manifold approximation and projection (UMAP)^45^. Quantitative distance and nearest-neighbour analyses were performed in the original latent spaces.

PHYLTER was implemented in Python using PyTorch. Model parameters were optimized by minimizing this objective using AdamW^46^. Training was performed in full batches, with all OTUs in the training set contributing to each parameter update. Each model was trained for 100 epochs, and the model from the final epoch was used for subsequent analyses.

We compared candidate loss weights and latent dimensionalities using the inner validation sets, assessing morphological reconstruction performance and correspondence with reference phylogenetic distances while favouring a compact latent representation. Selected tuning results are shown in Extended Data Fig. 8a–g; results for additional evaluation metrics are provided in Supplementary Table 4. These comparisons supported loss weights of *β_z_*= 0.001, *β_y_*= 0.01 and *λ_dist_*= 6 (Extended Data Fig. 8a–c), and a latent representation comprising six phylogenetic dimensions and two residual dimensions (Extended Data Fig. 8d–g). The selected configuration was used for subsequent training and evaluation, including the held-out test analyses, simulated-fossil experiments and analyses of the complete REA and SEA datasets. The architecture of the selected PHYLTER model is shown in Extended Data Fig. 8h.

In the training run shown in Extended Data Fig. 8i, j, phylogenetic distance loss decreased rapidly and remained low after approximately 15–20 epochs, whereas reconstruction loss continued to decrease in both the training and validation sets.

Validation reconstruction loss decreased more gradually during later epochs, and neither validation loss showed a sustained increase.

### Simulated-fossil evaluation

To evaluate whether PHYLTER can infer the phylogenetic positions of previously unseen OTUs, we performed simulated-fossil evaluation experiments analogous to the pseudo-novel evaluation^47^. Extant OTUs used as test data in the double cross-validation were treated as simulated fossils. These OTUs were excluded by family from both model training and the molecular backbone tree, providing an independent evaluation of placement for previously unseen OTUs. After training the model on the corresponding training set, the excluded OTUs were projected into the learned phylogenetic latent space using only their morphological character data. Pairwise latent distances between each simulated-fossil and the reference OTUs were calculated and converted into predicted phylogenetic distances using a linear calibration model fitted to pairwise latent and patristic distances among training OTUs. The optimal attachment position and terminal branch length were subsequently inferred by exhaustive least-squares optimization over all branches of the fixed molecular backbone tree^48^.

Placement performance was evaluated using normalized attachment-point error (APE) and taxon recovery accuracy. Normalized APE was defined as

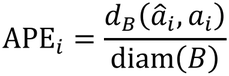

where *â_i_* and *a_i_* are the inferred and correct attachment points for OTUs *i*, respectively, *d_B_* is the distance along the backbone between these points, and diam(*B*) is the maximum pairwise tip distance on the backbone. A value of zero indicates an exact attachment-point match. Taxon recovery accuracy was defined as the proportion of placements recovering the correct taxonomic affiliation and was assessed at two levels: higher taxonomic groups and excluded family. Major-clade recovery was recorded when the inferred attachment point fell within the backbone region corresponding to the taxon’s known higher taxonomic groups. Family-stem recovery was recorded when the nearest representative family attachment point belonged to the correct excluded family. Representative family attachment points were defined as the medoids of their members’ correct attachment points on the pruned backbone. Ties were counted as correct when the true family was among the equally nearest candidates.

Recovery outcomes were averaged across model seeds and masking replicates within each OTUs before averaging across OTUs. To assess robustness to incomplete fossil preservation, we first evaluated a baseline condition with no additional masking. We then randomly masking observed morphological entries to reach final missing-data proportions of up to 70%, accounting for pre-existing missing entries. The maximum missing-data level of 70% was selected to approximate the missing-data proportion of the most incomplete fossil OTUs in our dataset, *Aigialosaurus* sp.

### Latent Traversal Analyses

To interpret the morphological variation represented by each latent dimension, we performed latent traversal using the trained decoder^49^. In the general analysis, each dimension was varied individually from −3*σ_d_* to +3*σ_d_*, while all other dimensions were fixed at zero. Here, *σ_d_* is the standard deviation of posterior mean coordinates among extant OTUs along dimension *d*. At each position, the decoder predicted a probability distribution over the states of each morphological character. For OTU-specific analyses, traversals were centred on each the posterior mean coordinates of each OTU. The focal dimension was varied from *μ_id_* − 3*σ_d_* to *μ_id_* + 3*σ_d_*, while all other dimensions were fixed at that the posterior mean values of that OTU. Here, *μ_id_* denotes the posterior mean coordinate of OTU *i* along dimension *d*. This procedure allowed changes in predicted character-state probabilities to be examined within the morphological context represented by the latent coordinates of each OTU.

Differences between predicted character-state distributions were quantified using Hellinger distance^50^:

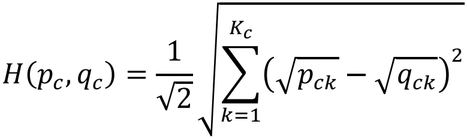

where *p_ck_* and *q_ck_* are the predicted probabilities of state *k* for character *c* under the two conditions being compared, and *K_c_* is the number of encoded states. Hellinger distance ranges from zero to one. For the general traversal, decoder response was measured between the distributions predicted at the two endpoints. In the OTU-specific Hellinger analysis, predictions were obtained at seven positions corresponding to offsets of −3σ to +3 σ, and the maximum Hellinger distance across all pairs of positions was used. Larger responses indicate greater changes in predicted state distributions along the focal dimension. To identify character states associated with the proximity of clades along individual latent dimensions, we calculated their shared predicted probability (Q) and its change relative to the extant mean coordinates (ΔQ):

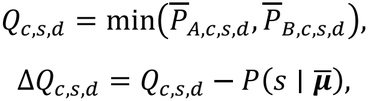

where 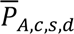 and 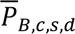 are the mean predicted probabilities of state *s* for character *c* across OTUs in clades *A* and *B*, respectively, evaluated at their posterior mean coordinates along dimension *d*, with all other dimensions fixed at the extant means. Taking the minimum of the two clade means ensured that high *Q* values reflected high predicted probabilities in both higher taxonomic groups. Δ*Q* values indicated an increase in shared predicted probability along the focal dimension. For each character, the state with the largest Δ*Q* was identified. Responses were also evaluated for character states directly corresponding to morphological evidence from previous studies (Supplementary Tables 1 and 2). Probabilities were summed over constituent states when multiple states were considered jointly. Representative character states were selected for visualization based on *Q*, Δ*Q*, agreement with observed states and correspondence to previously proposed morphological evidence.

### Categorisation of characters based on developmental origins

To analyse biological aspects of the character combinations in the latent dimensions in PHYLTER, where the morphological characters were treated purely as categorical data, we compared character state responses in each dimension with the developmental origins of the characters. Here, based on refs. 51, 52, the skeletal elements were classified into nine developmental origin categories: cranial neural crest cell (CNCC)-derived neurocranium, head mesoderm-derived neurocranium, CNCC-derived viscerocranium (quadrate) and dermatocranium, CNCC-head mesoderm interface, head mesoderm-derived dermatocranium, occipital somites, postoccipital somites, lateral plate mesoderm (LPM)-derived lateral body wall, and LPM-derived limbs. Non-skeletal elements in the character matrices comprise the scales and tongues, and were classified into one category: the surface ectoderm and tongue. Those ten categories were coded in 0–9, respectively (Supplementary Data 2).

## Data availability

The datasets generated during the current study are available from the corresponding authors upon request.

## Code availability

The source code for PHYLTER and the scripts used for model training, evaluation and latent traversal analyses are publicly available on GitHub (https://github.com/sane0306/PHYLTER).

## Acknowledgements

We thank Megan Sims, K. Christopher Beard, Carl Mehling, and Roger Benson for access to mosasaur specimens (although we did not include newly obtained morphological data in this study); Shigeru Kuratani, Christopher T. Griffin, Tetsuto Miyashita, Koji Noshita, and Sophie Sanchez for discussion. This work was supported by MEXT KAKENHI grant number JP25H01422 (to T.H.) and Takeda Science Foundation Medical Research Grant (2025046603 to M.T.)

## Author contributions

T.H. conceived the original idea of the project, and T.H. and S.H. designed the project. S.H. and M.T. designed and developed the deep generative model. S.H. implemented the code and analysed the data. All the authors discussed the results, wrote the manuscript, and approved the final version of the manuscript.

## Ethics statement

This study used only previously published datasets and computational simulations. No new animal experiments or specimen collection were conducted, and ethical approval was not required.

## Additional information

**Supplementary information** is available for this paper.

**Correspondence and requests for materials** should be addressed to T.H. and M.T.

---

**Extended Data Fig. 1.**
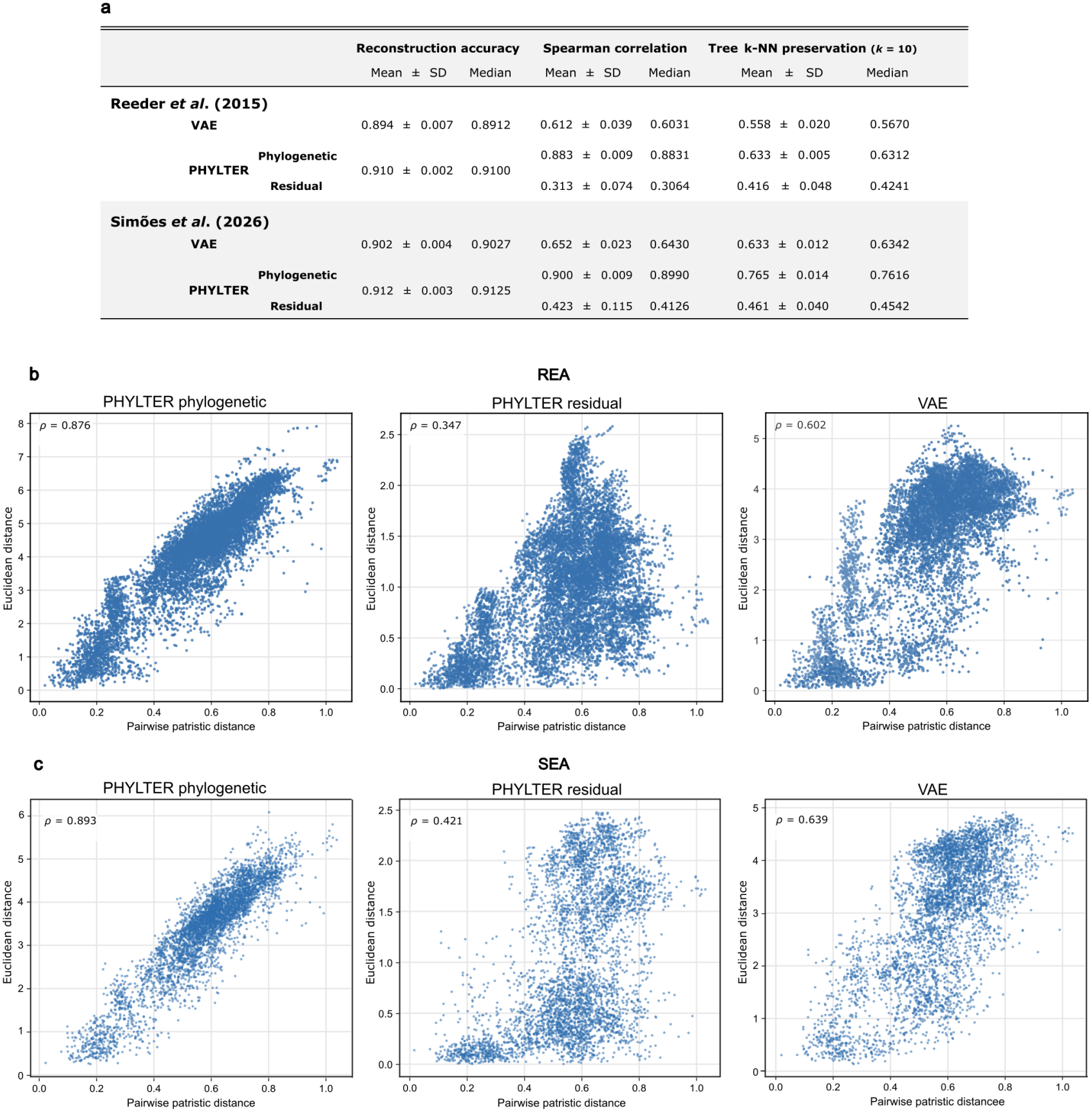
Summary of model performance on the REA and SEA datasets. **a,** Reconstruction accuracy, Spearman’s rank correlation between latent Euclidean distances and reference phylogenetic patristic distances, and tree k-NN preservation (k = 10) for REA and SEA. Values are means ± s.d. and medians across ten training seeds. Reconstruction accuracy is evaluated using the complete latent representation of each model; distance-based metrics are evaluated separately for PHYLTER’s phylogenetic and residual components and for the VAE representation. **b, c,** Relationships between reference phylogenetic patristic distances and latent Euclidean distances among extant taxa in REA (b) and SEA (c). Columns show PHYLTER’s phylogenetic component, PHYLTER’s residual component and the VAE representation, respectively. Each point represents a unique pair of extant OTUs; Spearman’s ρ is indicated in each plot. Representative training seeds were selected as those closest to the median performance across ten seeds, using the same trained models as in the main-text UMAP visualizations and latent traversal analyses.

**Extended Data Fig. 2.**
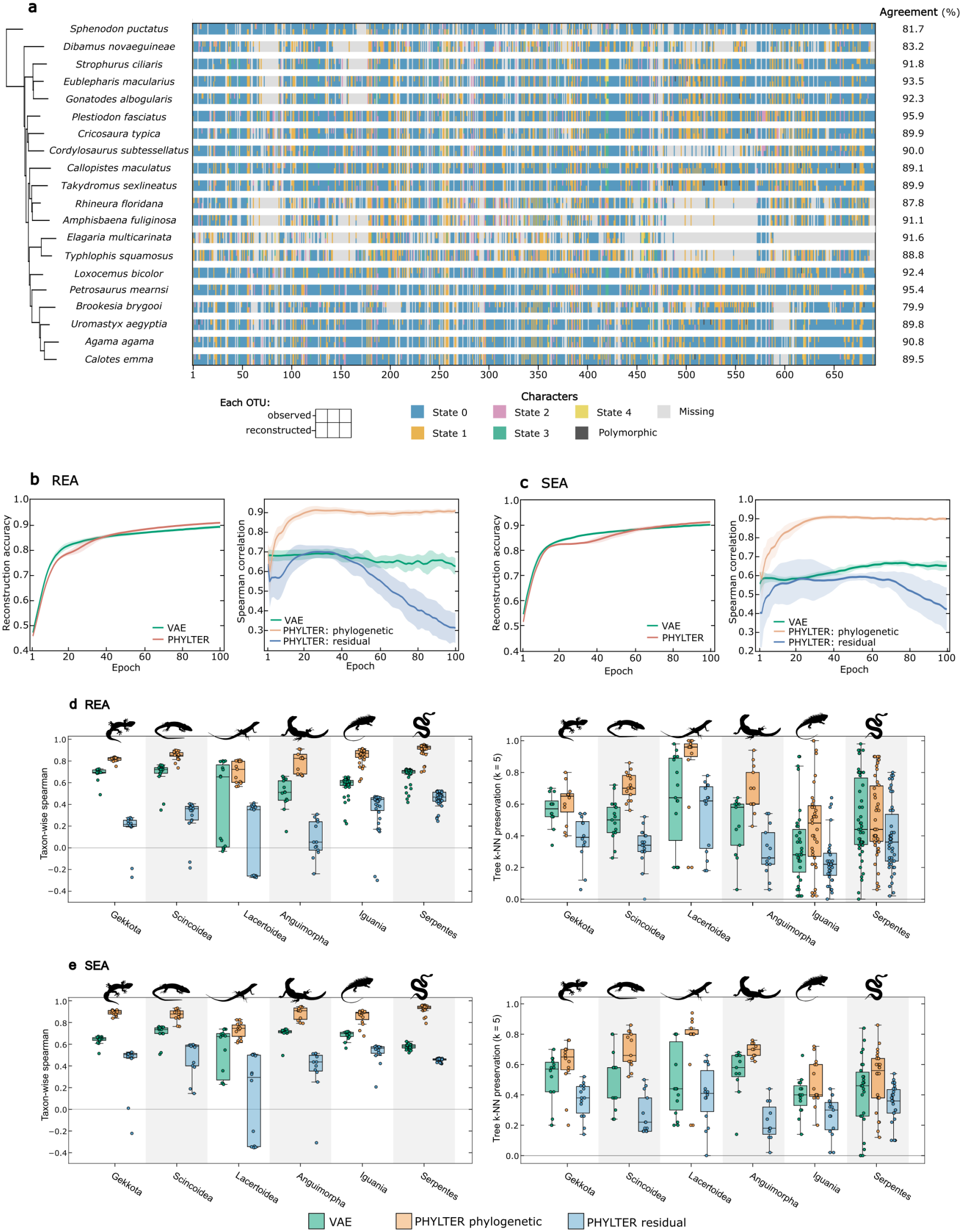
Character reconstruction, learning trajectories and taxon-wise correspondence with the reference phylogeny. **a,** Observed and PHYLTER-reconstructed character states for 20 extant operational taxonomic units (OTUs) spanning higher taxonomic groups in REA. For each OTU, upper and lower rows show observed and reconstructed states, respectively; columns represent morphological characters. Colours denote character states, polymorphic entries and missing data. Agreement is calculated over observed, non-polymorphic entries. The reference molecular phylogeny is pruned to the displayedOTUs. **b, c,** Learning trajectories over 100 epochs for REA (**b**) and SEA (**c**). Left, reconstruction accuracy for PHYLTER and the VAE; right, Spearman correlations between latent Euclidean and reference-tree patristic distances for PHYLTER’s phylogenetic and residual components and the VAE representation. Lines show means and shaded bands show ±1 s.d. across ten training seeds. **d, e,** Spearman correlations (left) and tree k-NN preservation (*k* = 5; right), grouped byhigher taxonomic groups, for REA (d) and SEA (e). Metrics compare each focal OTU with all other extant, irrespective of higher taxonomic groupsmembership. Neosphenodontia and Dibamia are omitted from these panels owing to small sample sizes. Points show individual OTU means across ten training seeds. Boxes show interquartile ranges, central lines show medians, and whiskers extend to the most extreme observations within 1.5 interquartile ranges of the box limits.

**Extended Data Fig. 3.**
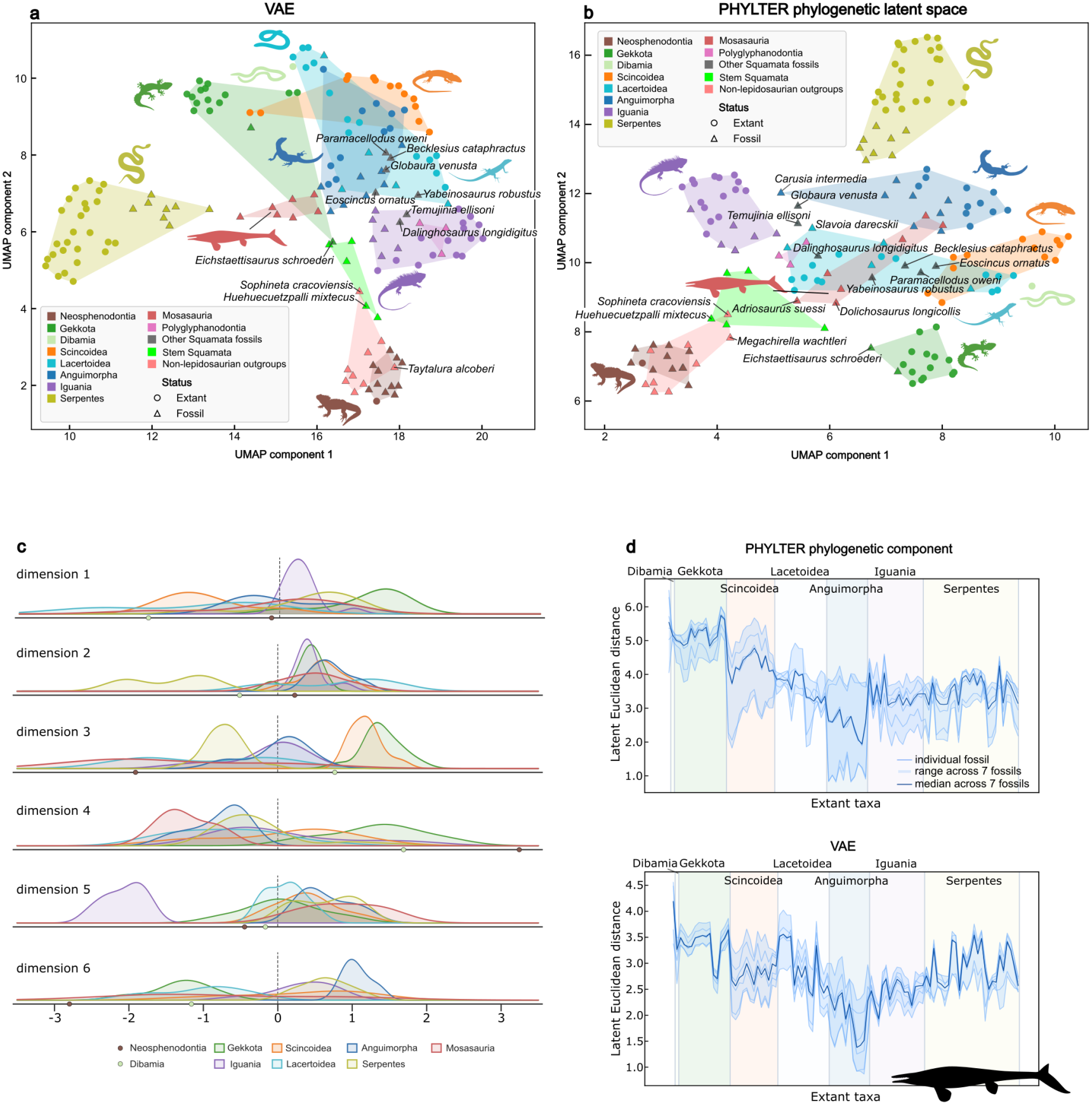
Latent representations of extant and fossil OTUs in the SEA dataset. **a, b,** Uniform manifold approximation and projection (UMAP) of the VAE latent space (**a**) and PHYLTER phylogenetic latent space (**b**) for the SEA dataset. Circles and triangles indicate extant and fossil OTUs, respectively. Extant OTUs are coloured by higher taxonomic groups. Mosasauria, Polyglyphanodontia, stem Squamata and non-lepidosaurian outgroups have separate colours. Other fossils receive the colour of their reference-tree group when their nearest extant neighbour belongs to that group in at least six of ten PHYLTER model seeds; remaining fossils are grey. Neighbours are identified using Euclidean distances in the original six-dimensional phylogenetic latent space. Identical taxon colours are used in both panels. Shaded polygons indicate convex hulls of the corresponding coloured OTUs. Selected fossil OTUs are labelled. **c,** Distributions of PHYLTER phylogenetic latent coordinates along each of the six dimensions. Curves and points show kernel density estimates and individual OUTs’ coordinates for Neosphenodontia (n =1) and Dibamia (n = 2), respectively. **d,** Euclidean distances from seven mosasaurian OTUs to extant OTUs in the PHYLTER phylogenetic latent space (top) and VAE latent space (bottom). Distances are first summarized by their median across ten model seeds for each fossil–extant taxon pair. Light blue lines show these medians for individual fossils. Dark blue lines and shaded bands indicate their median and minimum-to-maximum range across the seven fossil OTUs, respectively. Silhouettes were obtained from PhyloPic (https://www.phylopic.org/).

**Extended Data Fig. 4.**
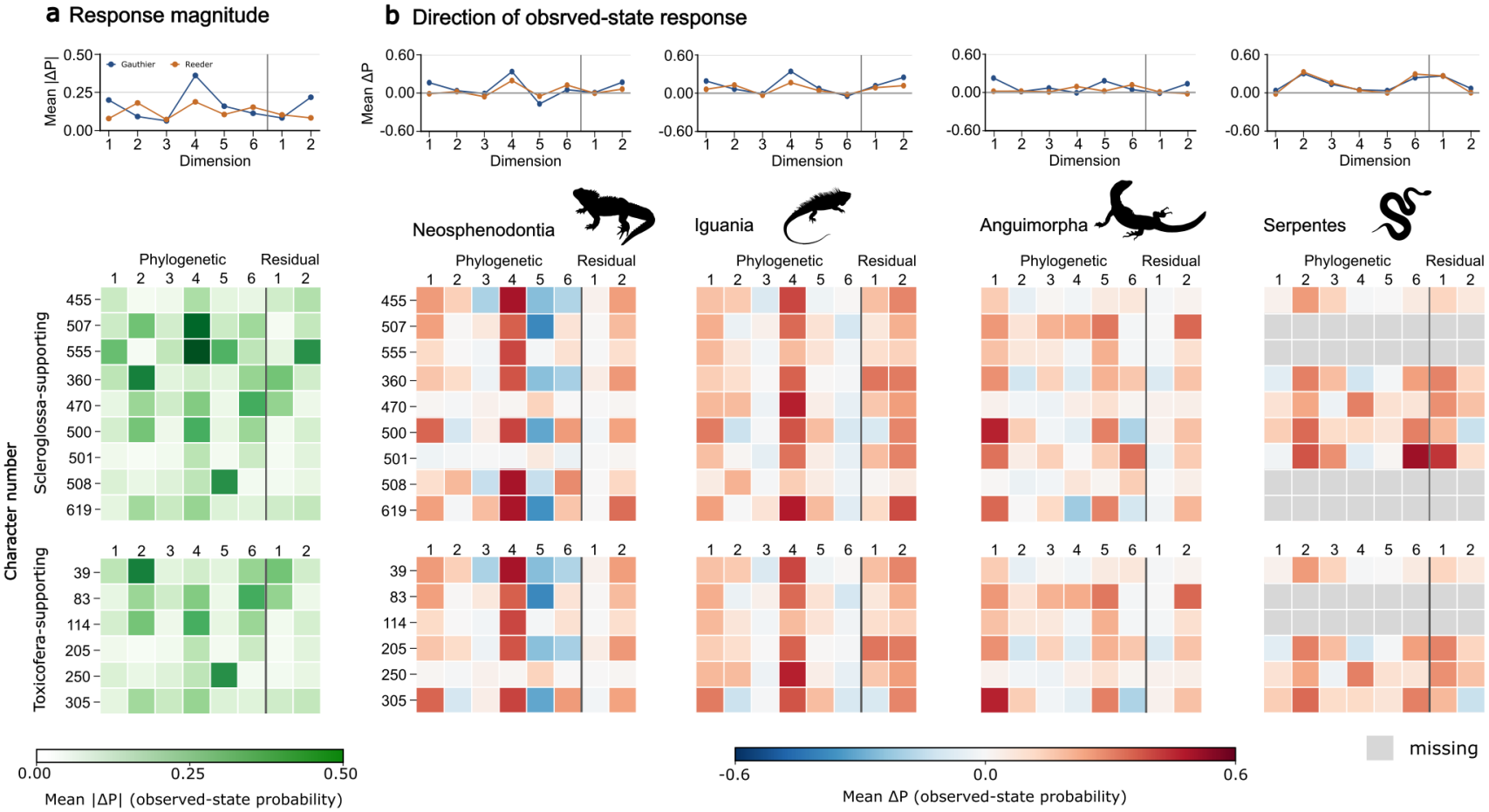
Differential representation of morphological characters supporting competing squamate phylogenetic hypotheses. **a,** Mean absolute changes in observed-state probabilities (|ΔP|) across six phylogenetic and two residual latent dimensions for nine characters supporting Pan-Scleroglossa^13^ and six characters supporting Toxicofera^17^. Responses were averaged across Neosphenodontia and Iguania for the former character set, and across Iguania, Anguimorpha, and Serpentes for the latter, with equal weighting of clades. **B,** Mean signed changes in observed-state probabilities (ΔP) for each character and higher taxonomic group. For each OTU, the probability of its observed character state was evaluated by varying a single latent dimension from the mean of all extant OTUs to its observed latent coordinate while fixing the remaining dimensions at their means. Red and blue indicate increases and decreases in observed-state probabilities, respectively. Grey cells indicate missing observations. Line plots above the heatmaps summarize the mean responses across characters within each character set.

**Extended Data Fig. 5.**
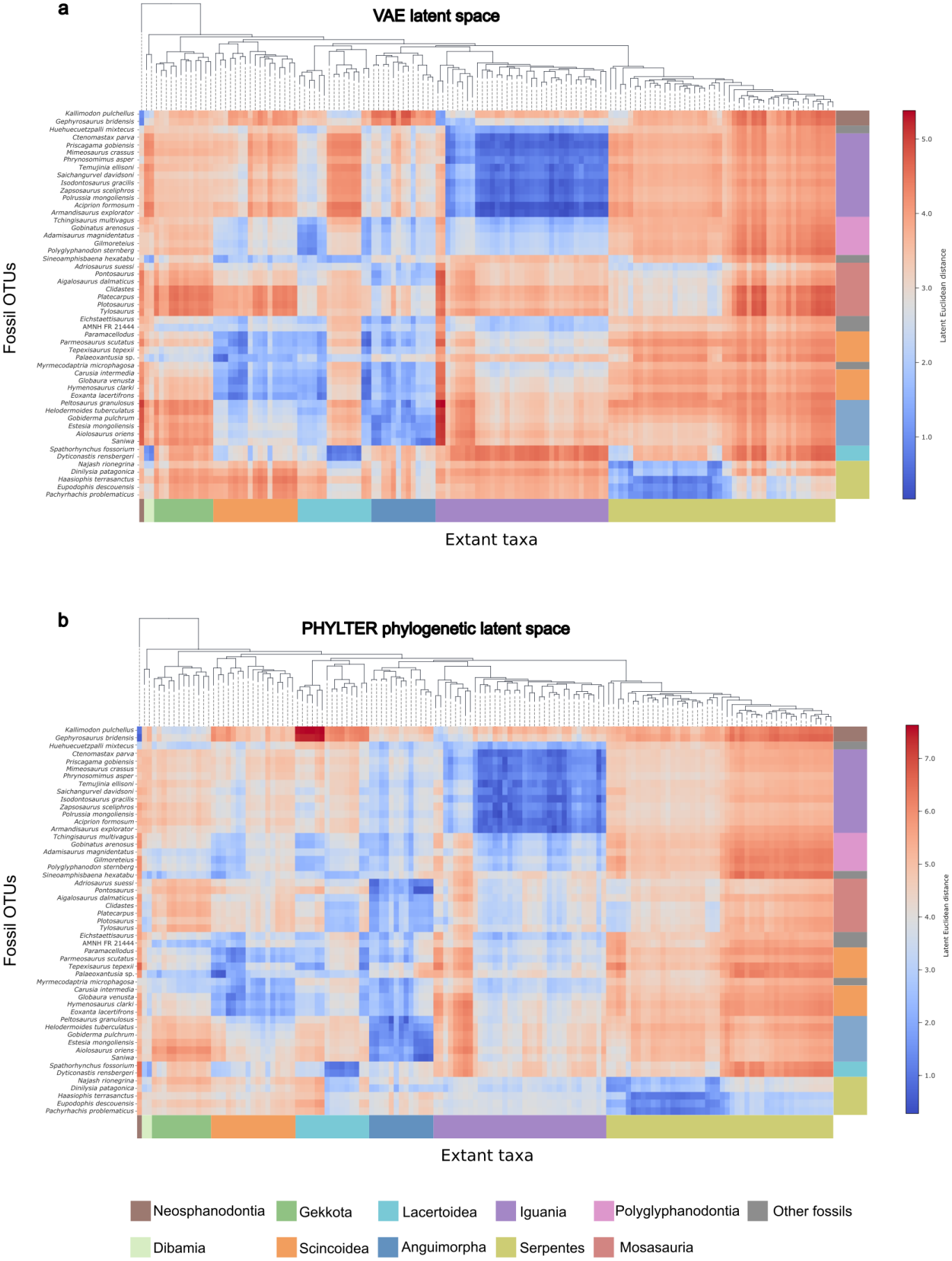
Fossil-to-extant latent distances in the REA dataset. **a, b,** Heatmaps of Euclidean distances between fossil and extant taxa in the VAE latent space (**a**) and PHYLTER’s phylogenetic latent space (**b**). Rows represent fossil taxa and columns represent extant OTU. Cell colours indicate distances in the original latent spaces, with blue and red indicating smaller and larger distances, respectively; colour scales differ between panels. Coloured annotation bars identify fossil groups (right) and extant higher taxonomic groups (bottom), using the same taxon colours as the UMAP visualizations in Fig. 3a, b. Distances are calculated from the same trained model seeds used for the corresponding UMAP visualizations, without averaging across seeds. The dendrogram above each heatmap shows relationships among extant OTUs.

**Extended Data Fig. 6.**
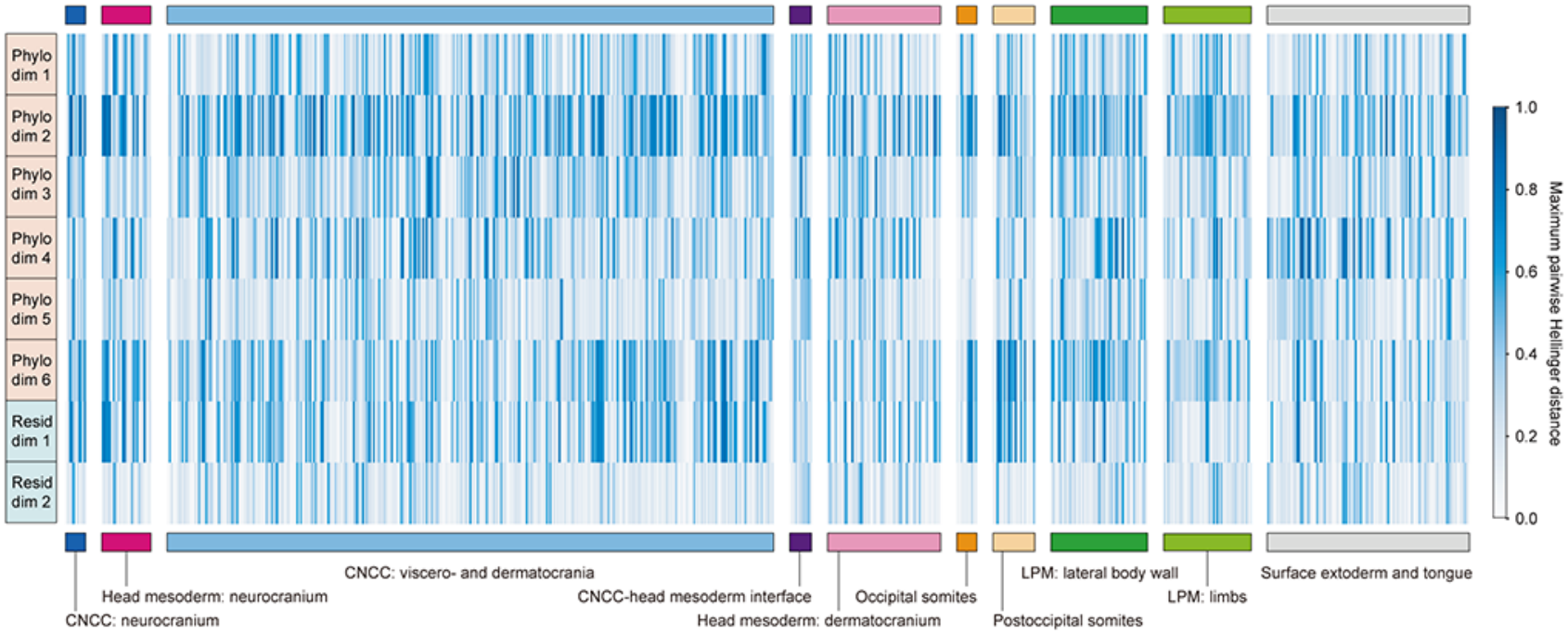
Maximum pairwise Hellinger distances of 691 characters of REA in developmental origin categories. CNCC, cranial neural crest cell; LPM, lateral plate mesoderm; Phylo dim 1–6, Phylogenetic Dimensions 1–6; Resid dim 1 and 2, Residual Dimension 1and 2.

**Extended Data Fig. 7.**
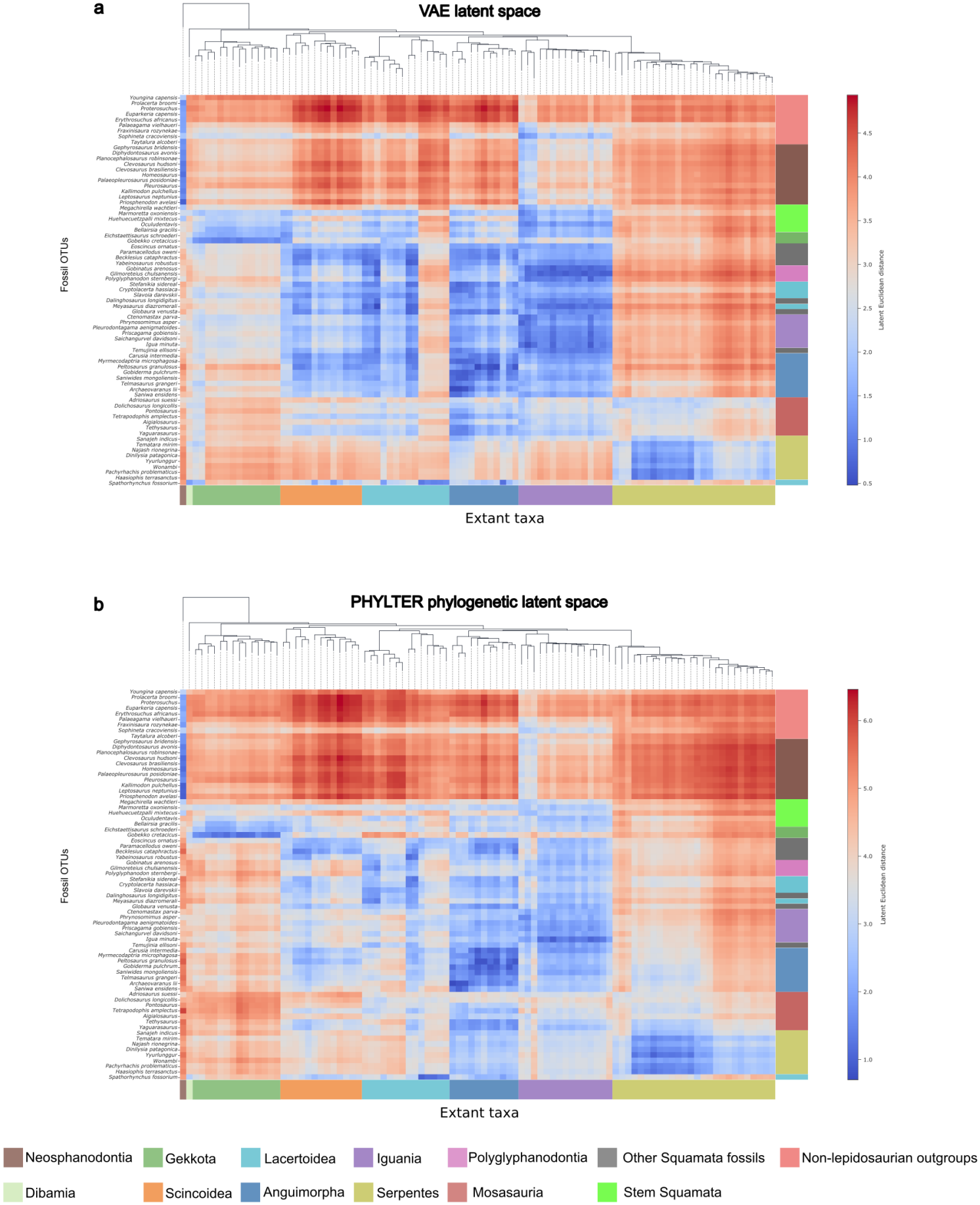
Fossil-to-extant latent distances in the SEA dataset. **a, b,** Heatmaps of Euclidean distances between fossil and extant OTUs in the VAE latent space (a) and PHYLTER’s phylogenetic latent space (b). Rows represent fossil OTUsand columns represent extant taxa. Cell colours indicate distances in the original latent spaces, with blue and red indicating smaller and larger distances, respectively; colour scales differ between panels. Coloured annotation bars identify fossil groups (right) and extant higher taxa (bottom), using the same taxon colours as the UMAP visualizations in Extended Data Fig. 3a, b. Distances are calculated from the same trained model seeds used for the corresponding UMAP visualizations, without averaging across seeds. The dendrogram above each heatmap shows relationships among extant OTUs.

**Extended Data Fig. 8.**
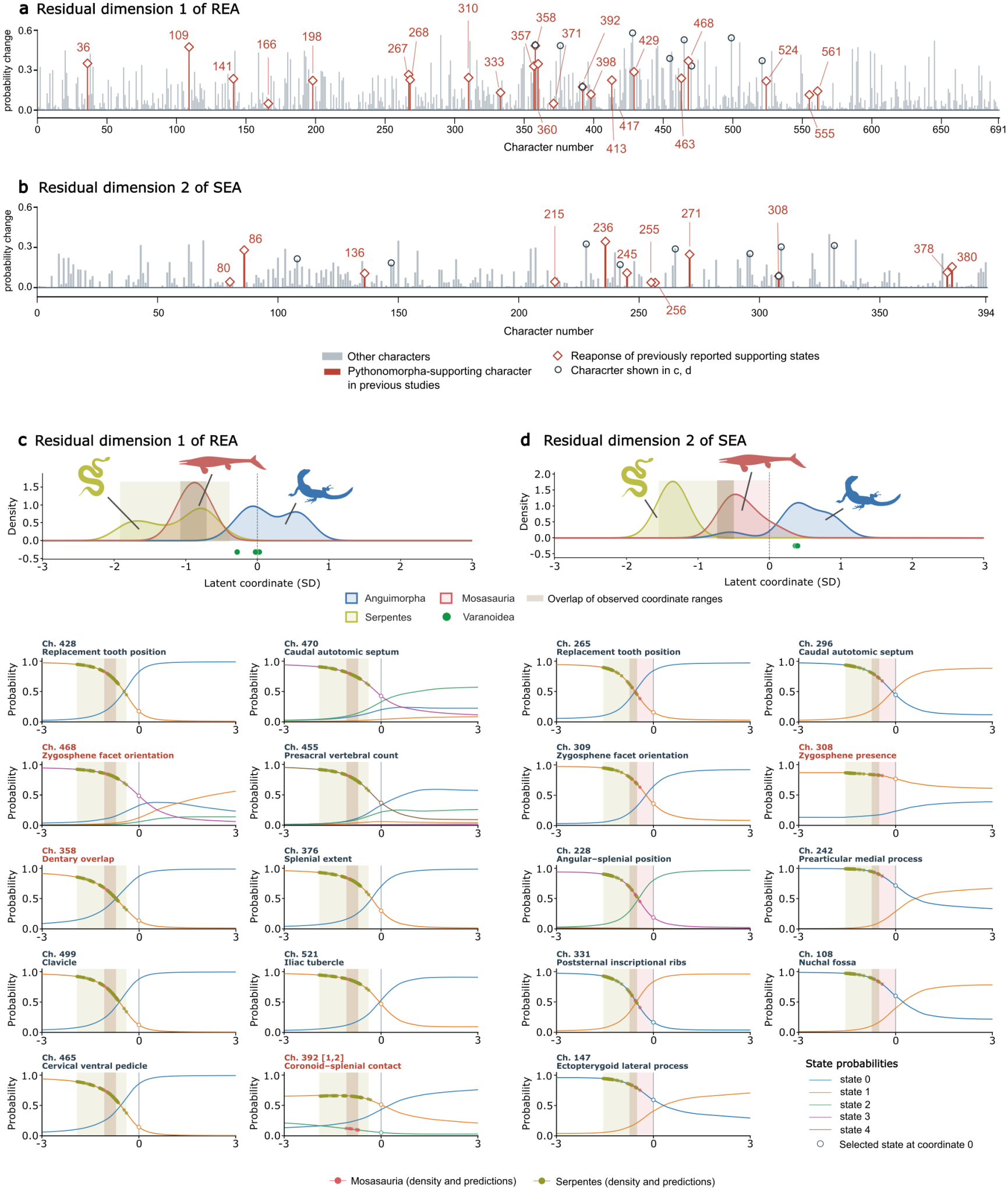
Morphological character-state responses in the residual latent space shared by Mosasauria and Serpentes. **a, b,** Changes in shared predicted state probabilities (ΔQ) for morphological characters in Residual Dimension 1 of REA (a) and Residual Dimension 2 of SEA (b). For each character, the state with the highest shared predicted probability (Q), defined as the lower of the two clade-mean probabilities, was selected. ΔQ was calculated relative to the probability at the mean latent coordinate of extant taxa. Red indicates states supporting the Pythonomorpha hypothesis in previous studies (Supplementary Information). Open diamonds indicate ΔQ for the corresponding states or state sets reported in those studies. Open circles indicate characters illustrated in **c** and **d**. **c, d,** Latent traversals of selected characters with high shared predicted probabilities (Q ≥ 0.75) and substantial increases in probability (ΔQ ≥ 0.15) for REA (c) and SEA (d). Density distributions show the residual coordinates of Mosasauria and Serpentes. Shaded bands indicate their observed coordinate ranges and the overlap between them. Coloured curves represent individual character states, with thicker lines highlighting selected states. Dashed red curves represent summed probabilities for previously reported supporting state sets. Points indicate predictions at individual OTUs coordinates. All other latent dimensions were fixed at their respective means among extant OTUs.

**Extended Data Fig. 9.**
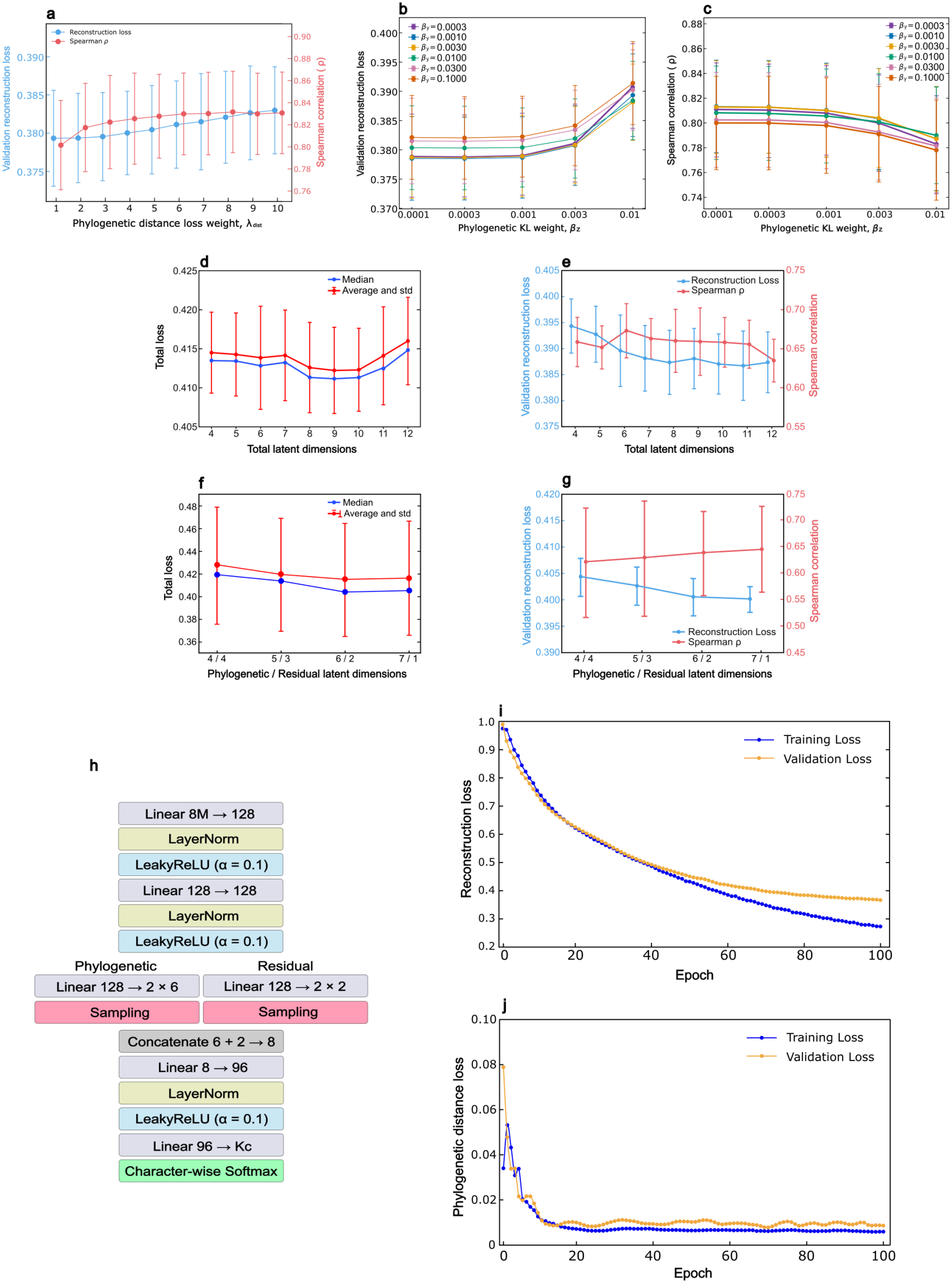
Hyperparameter tuning and detailed architecture of PHYLTER. **a,** Validation reconstruction loss and Spearman correlation between latent phylogenetic distances and reference phylogenetic distances across candidate phylogenetic distance loss weights, *λ_dist_*. **b, c,** Validation reconstruction loss (b) and Spearman correlation (c) across combinations of phylogenetic and residual KL weights, *β_z_* and *β_y_*. **d, e,** Total loss (d), validation reconstruction loss and Spearman correlation (e) across candidate total latent dimensionalities. **f, g,** Corresponding metrics for different allocations of eight latent dimensions between the phylogenetic and residual components. Values in a–g are summarized across inner-validation runs (Methods). Points show means, with error bars indicating s.d.; blue points in d, f additionally show medians. The selected configuration has six phylogenetic and two residual dimensions, with *λ_dist_* = 6, *β_z_* = 0.001 and *β_y_* = 0.01. **h,** Detailed architecture of PHYLTER, showing the encoder, phylogenetic and residual components, and decoder from top to bottom. **i, j,** Trajectories of training and validation reconstruction loss (i) and phylogenetic distance loss (j) for an example training run.

## References

1. Donoghue, M. J., Doyle, J. A., Gauthier, J., Kluge, A. G. & Rowe, T. The importance. of fossils in phylogeny reconstruction. Annu. Rev. Ecol. Syst. 20, 431–460 (1989).

2. Quental, T. B. & Marshall, C. R. Diversity dynamics: molecular phylogenies need. the fossil record. Trends Ecol. Evol. 25, 434–441 (2010).

3. Slater, G. J., Harmon, L. J. & Alfaro, M. E. Integrating fossils with molecular phylogenies improves inference of trait evolution. Evolution 66, 3931–3944 (2012).

4. Ronquist, F. et al. A total-evidence approach to dating with fossils, applied to the. early radiation of the Hymenoptera. Syst. Biol. 61, 973–999 (2012).

5. Lee, M. S. Y. & Palci, A. Morphological phylogenetics in the genomic age. Curr. Biol. 25, R922–R929 (2015).

6. Oyston, J. W., Wilkinson, M., Ruta, M. & Wills, M. A. Molecular phylogenies map to biogeography better than morphological ones. *Commun*. Biol. 5, 521 (2022).

7. Morishita, Y. et al. An archetype and scaling of developmental tissue dynamics across species. Nat. Commun. 14, 8199 (2023).

8. Narita, Y. & Kuratani, S. Evolution of the vertebral formulae in mammals: a perspective on developmental constraints. J. Exp. Zool. B Mol. Dev. Evol. 304B, 91–106 (2005).

9. Kingma, D. P. & Welling, M. Auto-Encoding Variational Bayes. Preprint at *arXiv.* https://arxiv.org/abs/1312.6114 (2013).

10. Uetz, P., Freed, P., Aguilar, R., Reyes, F., Kudera, J. & Hošek, J. (eds.) (2026). The Reptile Database. http://www.reptile-database.org (accessed 11 December 2026).

11. Estes, R., de Queiroz, K. & Gauthier, J. Phylogenetic relationships within Squamata. in Phylogenetic Relationships of the Lizard Families: Essays Commemorating Charles L. Camp (eds Estes, R. & Pregill, G. K.) 119–281 (Stanford University Press, Stanford, 1988).

12. Conrad, J. L. Phylogeny and systematics of Squamata (Reptilia) based on. morphology. Bull. Am. Mus. Nat. Hist. 310, 1–182 (2008).

13. Gauthier, J. A., Kearney, M., Maisano, J. A., Rieppel, O. & Behlke, A. D. B. Assembling the squamate tree of life: perspectives from the phenotype and the fossil record. Bull. Peabody Mus. Nat. Hist. 53, 3–308 (2012).

14. Zheng, Y. & Wiens, J. J. Combining phylogenomic and supermatrix approaches, and a time-calibrated phylogeny for squamate reptiles (lizards and snakes) based on 52 genes and 4162 species. Mol. Phylogenet. Evol. 94, 537–547 (2016).

15. Streicher, J. & Wiens, J. J. Phylogenomic analyses of more than 4000 nuclear loci resolve the origin of snakes among lizard families. Biol. Lett. 13, 20170393 (2017).

16. Simões, T. R., Tollis, M. & Burbrink, F. T. Origin and early evolution of squamates and their kin: from fossils to genomes. Annu. Rev. Ecol. Evol. Syst. 56, 265–290 (2025).

17. Reeder, T. W. et al. Integrated analyses resolve conflicts over squamate reptile. phylogeny and reveal unexpected placements for fossil taxa. PLoS ONE 10, e0118199 (2015).

18. Pyron, R. A. Novel approaches for phylogenetic inference from morphological data. and total-evidence dating in squamate reptiles (lizards, snakes, and amphisbaenians). Syst. Biol. 66, 38–56 (2017).

19. Simões, T. R. et al. The origin of squamates revealed by a Middle Triassic lizard. from the Italian Alps. Nature 557, 706–709 (2018).

20. Wiens, J. J., Brandley, M. C. & Reeder, T. W. Why does a trait evolve multiple times within a clade? Repeated evolution of snakelike body form in squamate reptiles. Evolution 60, 123–141 (2006).

21. Wiens, J. J. et al. Combining phylogenomics and fossils in higher-level squamate reptile phylogeny: molecular data change the placement of fossil taxa. Syst. Biol. 59, 674–688 (2010).

22. Simões, T. R. et al. Exceptional brain and ecological diversity in the earliest snakes. Nature 657, 170–178 (2026).

23. Higgins, I. et al. β-VAE: learning basic visual concepts with a constrained variational framework. in International Conference on Learning Representations (2017).

24. Gibbs, A. L. & Su, F. E. On choosing and bounding probability metrics. Int. Stat. Rev. 70, 419–435 (2002).

25. Garberoglio, F. F. et al. New skulls and skeletons of the Cretaceous legged snake Najash, and the evolution of the modern snake body plan. Sci. Adv. 5, eaax5833 (2019).

26. Haeckel, E. Generelle Morphologie der Organismen. Zweiter Band: Allgemeine Entwickelungsgeschichte der Organismen (Georg Reimer, Berlin, 1866).

27. McDowell, S. B. Jr. & Bogert, C. M. The systematic position of Lanthanotus and the affinities of the anguinomorphan lizards. Bull. Am. Mus. Nat. Hist. 105, 1–142 (1954).

28. Polcyn, M. J., Augusta, B. G. & Zaher, H. Reassessing the morphological foundations of the pythonomorph hypothesis. in The Origin and Early Evolutionary History of Snakes (eds Gower, D. J. & Zaher, H.) 125–156 (Cambridge University Press, Cambridge, 2022).

29. Cope, E. D. On the reptilian orders Pythonomorpha and Streptosauria. Proc. Boston Soc. Nat. Hist. 12, 250–266 (1869).

30. Lee, M. S. Y. The phylogeny of varanoid lizards and the affinities of snakes. Philos. Trans. R. Soc. Lond. B Biol. Sci. 352, 53–91 (1997).

31. Lee, M. S. Y. Convergent evolution and character correlation in burrowing reptiles: towards a resolution of squamate relationships. Biol. J. Linn. Soc. 65, 369–453 (1998).

32. Lee, M. S. Y., Bell, G. L. Jr. & Caldwell, M. W. The origin of snake feeding. Nature 400, 655–659 (1999).

33. Caldwell, M. W. Squamate phylogeny and the relationships of snakes and mosasauroids. Zool. J. Linn. Soc. 125, 115–147 (1999).

34. Russell, D. A. Systematics and morphology of American mosasaurs (Reptilia, Sauria). Bull. Peabody Mus. Nat. Hist. 23, 1–237 (1967).

35. Rieppel, O. & Zaher, H. The braincases of mosasaurs and *Varanus*, and the relationships of snakes. Zool. J. Linn. Soc. 129, 489–514 (2000).

36. Brandley, M. C., Huelsenbeck, J. P. & Wiens, J. J. Rates and patterns in the evolution of snake-like body form in squamate reptiles: evidence for repeated re-evolution of lost digits and long-term persistence of intermediate body forms. Evolution 62, 2042–2064 (2008).

37. Bergmann, P. J. & Morinaga, G. The convergent evolution of snake-like forms by divergent evolutionary pathways in squamate reptiles. Evolution 73, 481–496 (2019).

38. Morinaga, G. & Bergmann, P. J. Evolution of fossorial locomotion in the transition from tetrapod to snake-like in lizards. Proc. R. Soc. B 287, 20200192 (2020).

39. Camaiti, M. et al. Macroecological and biogeographical patterns of limb reduction in the world’s skinks. J. Biogeogr. 50, 428–440 (2023).

40. Ebel, R., Müller, J., Ramm, T., Hipsley, C. & Amson, E. First evidence of convergent lifestyle signal in reptile skull roof microanatomy. BMC Biol. 18, 185 (2020).

41. Anelli, V., Bars-Closel, M., Herrel, A. & Kohlsdorf, T. Different selection regimes explain morphological evolution in fossorial lizards. Funct. Ecol. 38, 1250–1264 (2024).

## References

42. Varma, S. & Simon, R. Bias in error estimation when using cross-validation for model selection. BMC Bioinformatics 7, 91 (2006).

43. Roberts, D. R. et al. Cross-validation strategies for data with temporal, spatial, hierarchical, or phylogenetic structure. Ecography 40, 913–929 (2017).

44. Lee, J. A. & Verleysen, M. Quality assessment of dimensionality reduction: rank-based criteria. Neurocomputing 72, 1431–1443 (2009).

45. McInnes, L., Healy, J. & Melville, J. UMAP: Uniform Manifold Approximation and Projection for Dimension Reduction. Preprint at https://arxiv.org/abs/1802.03426 (2018).

46. Loshchilov, I. & Hutter, F. Decoupled weight decay regularization. in International Conference on Learning Representations (2019).

47. Adaïmé, M.-É., Kong, S. & Punyasena, S. W. Deep learning approaches to the phylogenetic placement of extinct pollen morphotypes. PNAS Nexus 3, pgad419 (2024).

48. Balaban, M., Sarmashghi, S. & Mirarab, S. APPLES: scalable distance-based phylogenetic placement with or without alignments. Syst. Biol. 69, 566–578 (2020).

49. Burgess, C. P., et al. Understanding disentangling in β-VAE. Preprint at https://arxiv.org/abs/1804.03599 (2018).

50. Gibbs, A. L. & Su, F. E. On choosing and bounding probability metrics. Int. Stat. Rev. 70, 419–435 (2002).

51. Hirasawa, T., & Kuratani, S. 2015. Evolution of the vertebrate skeleton: morphology, embryology, and development. Zool.l Lett. 1, 2.

52. Maddin, H. C., Piekarski, N., Sefton, E. M. & Hanken, J. 2016. Homology of the cranial vault in birds: new insights based on embryonic fate-mapping and character analysis. R. Soc. Open Sci. 3, 160356 (2016).

